# Long-lived yet plastic: multiple timescales of synaptic regulation *in vivo*

**DOI:** 10.64898/2026.12.18.775098

**Authors:** Marcel Weinreich, Nicola Katharina Hecht, Katharina Held, Laxmi Kumar Parajuli, David Elias Koser, Yu-Chao Liu, Johannes Knabbe, Thomas Kuner, Akos Kulik, Hannah Monyer

## Abstract

Adaptation to a changing environment requires a fine balance between long-term synaptic stability and rapid experience-dependent plasticity. How these seemingly opposing demands are reconciled *in vivo* remains poorly understood. Using longitudinal two-photon imaging, we focused on individual electrical synapses as they are ideally suited to establish a direct structure-function relationship and found that they persisted for months. Contrary to previous studies, molecular turnover occurred over weeks rather than hours, with region-dependent kinetics paralleling differences in synaptic variability. In stark contrast, sensory experience reversibly altered electrical coupling within hours, in a cell-type- and region-specific manner, without detectable structural remodeling. Yet these long-lived structures were rapidly dismantled following loss of a synaptic partner. Our findings reveal long-term synaptic maintenance and short-term functional adaptation as distinct, context-dependent forms of regulation acting on the same synaptic structures.

## Background

Adaptation of the nervous system in a changing environment requires reconfigurations in the developing and mature brain. In the vertebrate cortex, this has been studied mainly at chemical synapses of excitatory neurons (*1–3*). Receptor and channel insertion, post-translational modifications, changes in spine size and number, and regulation of transmitter release all render communication between neurons malleable over minutes to days (*1*, *2*). Yet synaptic stability must be maintained despite continual molecular replacement and ongoing functional modification ( *4*, *5*). Flexibility and stability thus likely rely on mechanisms operating across different timescales.

Protein turnover is a central variable underlying plastic cellular communication, and the lifetimes of proteins vary substantially among synaptic proteins, cellular compartments, cell types, and brain regions (*4*, *6–8*). Much of what is known about synaptic protein turnover is based on work with cultured neurons or acute preparations (*9*), but newer approaches now permit us to revisit non-resolved questions in the intact brain (*6*, *8*). Most importantly, it is warranted that molecular turnover, structural persistence and functional flexibility are determined concomitantly *in vivo* at identified synapses over time.

Here we sought to measure these properties *in vivo* by focusing on gap junctions between interneurons. In the adult neocortex, electrical coupling occurs predominantly among GABAergic interneurons, and connexin 36 (Cx36) is the principal neuronal gap junction protein (*10–13*). Since Cx36 forms gap junction channels that directly connect distinct compartments (usually dendrites) of two cells, labeling Cx36 provides a direct structural readout of the electrical synapses rather than a morphological proxy such as spine size. Its comparatively restricted expression and sparse distribution allow individual synapses to be resolved and followed up reliably across imaging sessions.

Cx36 supports electrical coupling preferentially between interneurons of the same type and is prominent between parvalbumin-positive (PV^+^) fast-spiking interneurons (*10–12*, *14*), although heterotypic coupling also occurs between distinct interneuron classes, including late-spiking neurogliaform cells (*15*). Expression peaks in the first two postnatal weeks and subsequently declines to adult levels (*16*). Once established, electrical synapses coordinate interneuron activity, thus accounting for the reported deficits in Cx36-deficient mice including altered gamma oscillations, spatial coding, short-term spatial memory (*17–19*) and impaired ocular dominance plasticity in visual cortex (*20*).

Electrical synapses are dynamic structures whose coupling strength can be regulated by post-translational modification, channel gating, trafficking, and protein exchange (*21–24*). However, Cx36 turnover and functional regulation have been estimated largely based on heterologous systems or preparations other than the intact mammalian brain. Junctional Cx36 was reported to have a half-life of 3.1 h in HeLa cells (*23*). Fast regulation within the range of minutes to hours was also shown for gap junction trafficking at the teleost Mauthner-cell synapse (*24*) and for phosphorylation of Cx35 and Cx36 in fish and mammalian retina (*22*, *25*, *26*). Changes in electrical coupling strength that were induced within minutes have furthermore been demonstrated between neurons of the thalamic reticular nucleus in acute slices (*27*, *28*). Together, these studies established that electrical synapses undergo rapid molecular and functional regulation and imply continuous restructuring of the synapse.

Such continual renewal, which has been proposed to be associated with a high energetic cost (*21*), raises a more fundamental question: how can one envisage a scenario allowing for both stability and flexibility at a given synapse?

Using chronic two-photon imaging of cortical Cx36 puncta over months, complemented by immunogold electron microscopy (EM), modeling, targeted ablation, and electrophysiology, we provide evidence that Cx36 gap junction plaques can remain structurally stable for months and yet retain region-specific molecular dynamics and functional plasticity over hours.

### Cx36-EGFP-labeled gap junctions exhibit regional differences regarding plaque numbers and size

To monitor electrical synapses *in vivo*, we used Cx36-EGFP transgenic mice (*29*). Of note, Cx36-EGFP can be incorporated into electrical synapses only in the presence of wild-type Cx36, ensuring correct localization to *bona fide* gap junction channels (*30*). Since Cx36 mRNA expression differs across brain regions (*16*, *31*, *32*), we asked how these differences are reflected at the protein level and focused on primary visual cortex (V1), medial entorhinal cortex (MEC) and cerebellum (Cb). Fluorescent plaque density was higher in cerebellum than in either cortical region, whereas plaque frequency was comparable between MEC and V1 (Fig. 1, A and B). Plaque diameter also differed among the three regions, with the largest plaques in cerebellum (median, 1.19 µm), intermediate-sized plaques in MEC (0.81 µm), and the smallest in V1 (0.67 µm; Fig. 1C). Thus, although the plaque number was comparable between V1 and MEC, differences in plaque diameter suggest regional differences in the amount of junctional Cx36. Within V1 and MEC, plaque density and diameter also varied with cortical depth (fig. S1D).

**Fig. 1.**
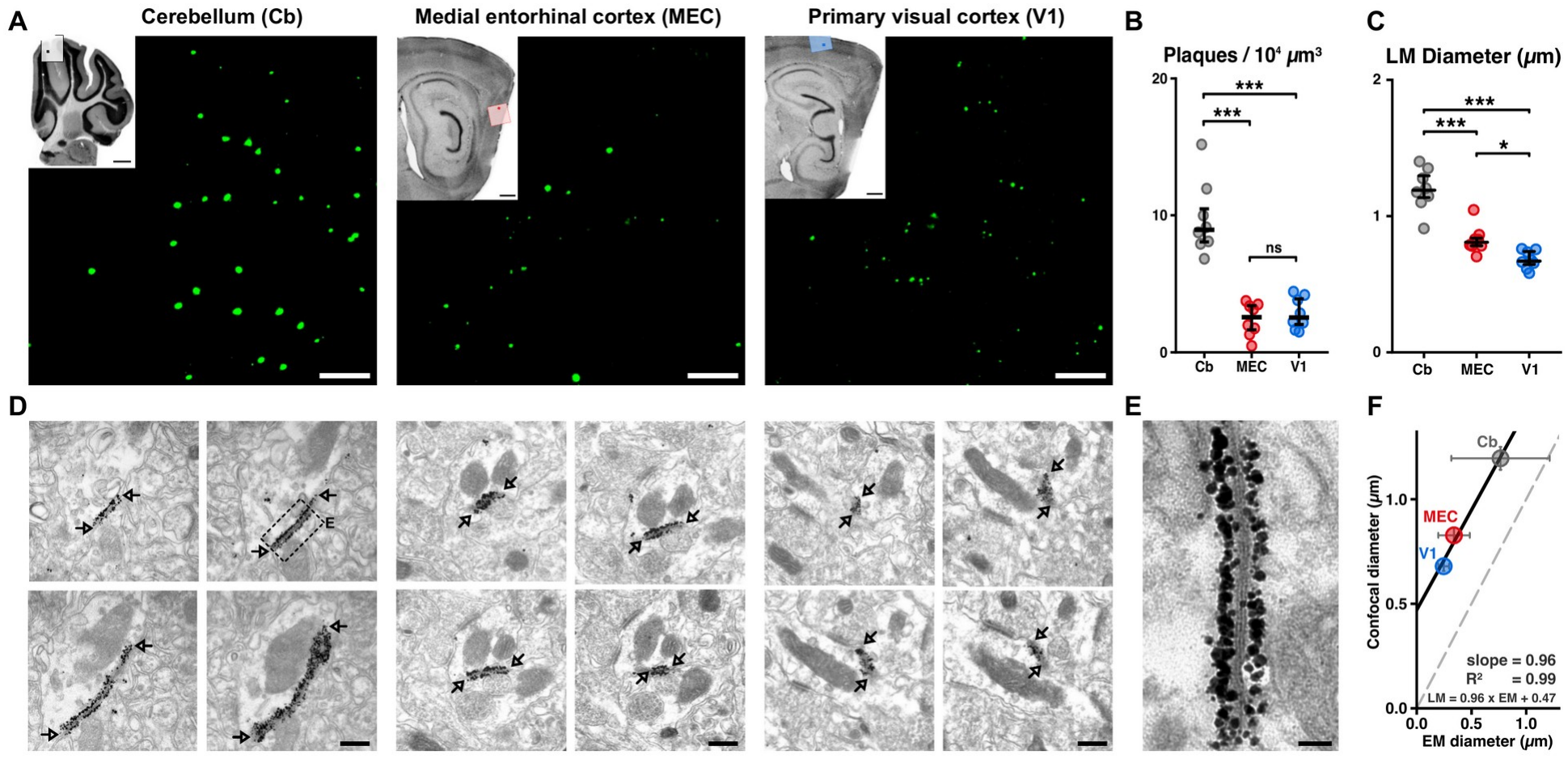
Cx36 plaques are regionally distinct and can be faithfully visualized via Cx36-EGFP. (**A**) Confocal maximum-intensity projections of Cx36-EGFP fluorescence in the molecular layer of cerebellum (Cb), layer II/III of medial entorhinal cortex (MEC), and primary visual cortex (V1), all from the same animal. Insets: sagittal brain overviews with the imaged region indicated; inset scale bars, 500 µm. Scale bars, 10 µm. (**B**) Cx36 plaque density (plaques per 10⁴ µm³). (**C**) Cx36 plaque diameter measured by confocal light microscopy (LM), per-hemisphere mean. In B and C, each dot, one hemisphere (*n* = 8 hemispheres from 4 mice); bars, median ± interquartile range; linear mixed-effects model with mouse as random intercept, Tukey-corrected pairwise comparisons. \*\*\**P* < 0.001; \**P* < 0.05. (**D**) Cx36-EGFP-labeled gap junctions in Cb, MEC, and V1; immunogold pre-embedding electron microscopy (EM) with antibody against EGFP. Arrows indicate gap junction borders; the dashed box marks the region magnified in E. Scale bars, 250 nm. (**E**) Magnified view showing the heptalaminar structure of a gap junction. Scale bar, 50 nm. (**F**) Confocal vs EM plaque diameter, regional means (EM, 17 plaques from 2 mice: Cb 6, MEC 6, V1 5). Error bars, SD for EM and SEM over hemispheres for confocal. Solid line, linear fit; dashed line, y = x.

To further corroborate these results, we performed immunogold electron microscopy. Cx36-EGFP localized to *bona fide* gap junctions, consistent with previous ultrastructural studies of Cx36-positive neuronal junctions (*13*, *33*, *34*). Thus, membrane specializations with the characteristic heptalaminar profile exhibited immunogold particles selectively at the cytoplasmic face of apposed plasma membranes. We did not detect unpaired hemichannels or intracellular aggregates, indicating that Cx36-EGFP was incorporated into fully assembled electrical synapses (Fig. 1, D and E). EM plaque diameters mirrored the confocal regional gradient (medians: Cb 0.76 µm, MEC 0.33 µm, V1 0.26 µm; fig. S1E) and scaled linearly with confocal measurements, with a constant offset across regions because plaques appear broadened in light microscopy (Fig. 1F). We conclude that Cx36-EGFP fluorescence provides a quantitative readout of individual electrical synapse structure. Since plaque diameter and fluorescence intensity correlate (fig. S1F), both accurately reflect junctional Cx36 content.

### Cortical Cx36 plaques undergo slow protein turnover in a region-specific manner

We next asked how individual cortical electrical synapses change over time by longitudinally imaging Cx36-EGFP puncta in V1 and MEC for up to 7 months. A total of 486 puncta in V1 (6 mice) and 877 puncta in MEC (7 mice) that were imaged once or twice per week and were scored at approximately 2-week intervals were analyzed using a predefined ordinal scoring system based on changes in puncta fluorescence relative to a reference session (see Materials and Methods). Surprisingly, Cx36 puncta showed long-term stability in both regions. In V1, 94.9% of puncta and in MEC 86.1% were detectable at the first and last imaging session. The remainder were either no longer detectable (3.3% in V1 and 10.1% in MEC) or appeared *de novo* (1.9% in V1 and 3.8% in MEC) in the course of the experiment. The strongest difference concerned fluorescence fluctuations within persistent plaques. Specifically, in V1, only 12.4% showed visible fluctuations, whereas in MEC 42.4% exhibited increases and/or decreases in fluorescence intensity (Fig. 2, A to C). The regional difference in plaque stability was independent of animal age, imaging duration, and analysis window (fig. S2, A to D). Overall, Cx36-EGFP-mediated connectivity within these two networks was preserved over months. However, the more frequent fluorescence changes in MEC reflected greater within-plaque structural variability over time in this region.

**Fig. 2.**
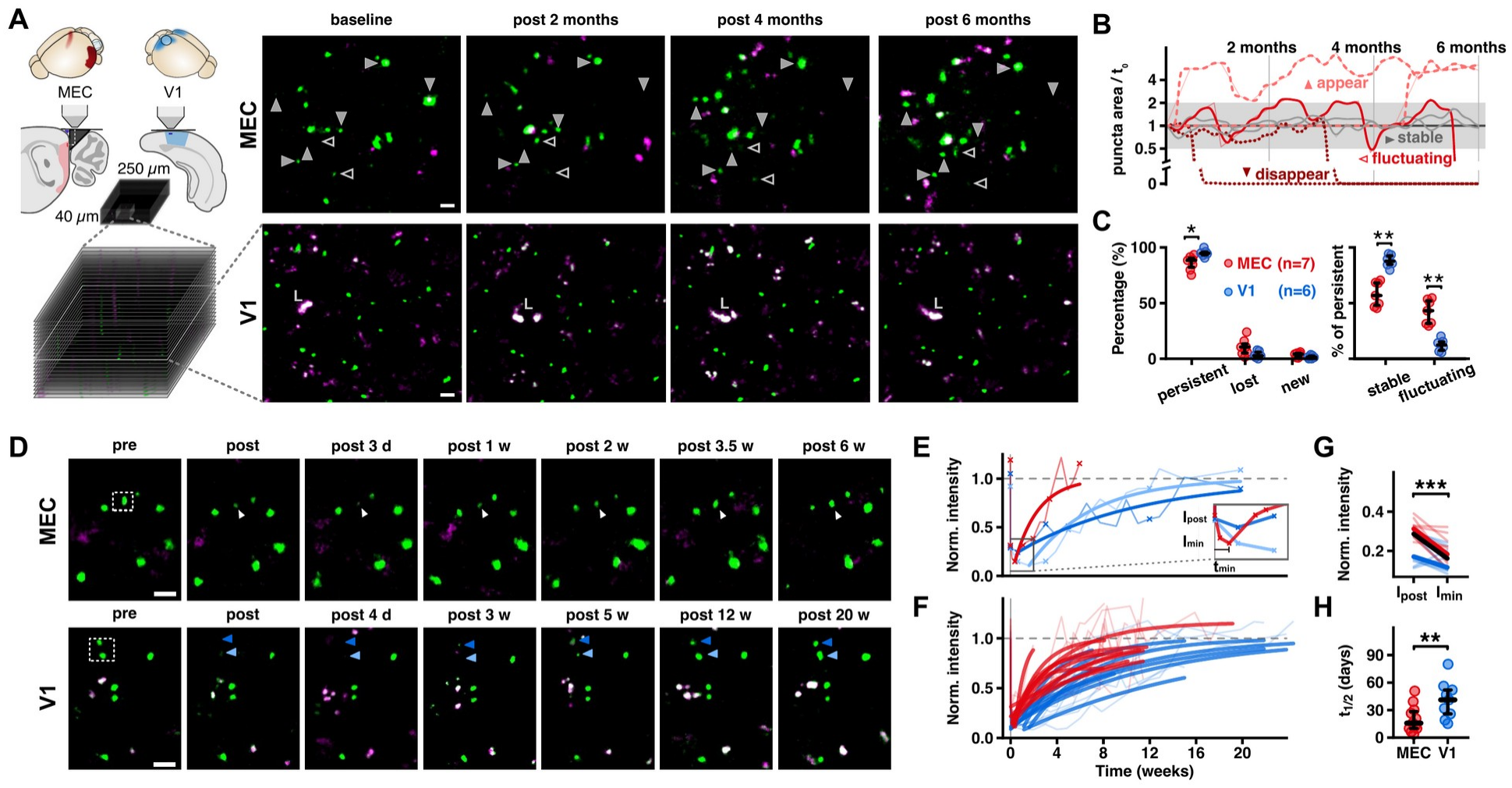
Cortical electrical synapses show region-specific stability and slow *in vivo* turnover. (**A**) Left: schematic of chronic in vivo two-photon imaging in medial entorhinal cortex (MEC) through a microprism implant and in primary visual cortex (V1) through a cranial window. Right: representative single z-slice images of Cx36-EGFP plaques in MEC and V1 at baseline and 2, 4, and 6 months after baseline. Magenta, autofluorescence in the red channel; “L”, autofluorescent lipofuscin granule. Arrowheads indicate example plaques tracked relative to baseline: filled upward, appearing; filled downward, disappearing; solid rightward, stable; open leftward, fluctuating. Scale bar, 5 µm. (**B**) Longitudinal punctum area traces for the MEC plaques indicated in A, expressed as area / area at first detection (t_0_) on a log2 axis. Thin lines, raw measurements; thick lines, Gaussian-smoothed trajectories. Gray band, stable range (0.5× to 2× baseline). Colors indicate classification: stable (gray), fluctuating (red), disappearing (dark red, dotted), appearing (pink, dashed). (**C**) Percentage of plaques per fate category in MEC and V1. Each dot, one mouse (MEC, *n* = 7; V1, *n* = 6). Bars, median ± interquartile range. Left: Wilcoxon rank-sum test, Holm–Bonferroni corrected across three fate categories (persistent, lost, new). Right: stable and intensity-fluctuating fractions calculated within persistent puncta only; Wilcoxon rank-sum test, Holm–Bonferroni corrected across both categories. \**P*_adj_ < 0.05, \*\**P*_adj_ < 0.01. (**D**) Two-photon image sequences of Cx36-EGFP plaques before bleaching, immediately after bleaching, and at subsequent time points following photobleaching within a 5 × 5 × 10 µm volume in MEC and V1. Arrowheads mark bleached plaque positions. Scale bar, 5 µm. (**E**) FRAP recovery curves for the plaques shown in D. MEC plaque, red, t_1/2_ ≈ 10 d; V1 plaques, light and dark blue, t_1/2_ ≈ 26 d and 52 d. Crosses, measured normalized intensities; thin line, raw trace; thick line, single-exponential fit. Dashed horizontal line, pre-bleach level. Inset: transient drop below the immediate post-bleach level before recovery. (**F**) FRAP recovery curves for all 20 sessions. MEC, *n* = 11 sessions from 8 mice; V1, *n* = 9 sessions from 6 mice. Thin lines, raw traces; thick lines, single-exponential fits. (**G**) Immediate post-bleach fluorescence intensity (I_post_), the first post-bleach scan or, when a later scan within 24 h was higher, the mean of all scans in that window, and the subsequent fluorescence minimum after that window (I_min_) for each FRAP session. Colored lines, individual sessions by region; bold colored lines, regional medians; black line, median of all sessions. Paired one-sided Wilcoxon signed-rank test. \*\*\**P* < 0.001; *n* = 20 sessions. The decrease also exceeded that expected from measurement noise and minimum selection under a monotonic recovery model (Monte Carlo test, *P* < 0.001; see Materials and Methods). (**H**) Fluorescence recovery half-time (t_1/2_) from exponential fits in MEC and V1. Each dot, one session. Bars, median ± interquartile range. Linear mixed-effects model with mouse as random intercept and the lowest post-bleach intensity as covariate. \*\**P* < 0.01 for region.

The persistence of plaques does not allow for distinguishing between slow turnover of Cx36 and rapid replacement of Cx36 channels within existing plaques, as suggested by previous studies (*23*, *24*). We therefore extended two-photon fluorescence recovery after photobleaching (FRAP) to longitudinal tracking of individual Cx36 plaques *in vivo* (Fig. 2D). Recovery unfolded over weeks, with median fluorescence half-times of approximately 5.9 weeks in V1 and 2.3 weeks in MEC (Fig. 2, E, F, and H). The regional difference in recovery half-time was not explained by differences in post-bleach intensity (fig. S2, E to I). Thus, months-long plaque persistence was accompanied by slow, region-dependent Cx36 turnover. The faster turnover in MEC than in V1 matched the greater within-plaque variability of Cx36-EGFP plaques in this region.

Of note, 16 of 20 recovery traces were biphasic and first showed a further fluorescence decrease below the immediate post-bleach level before recovery began (Fig. 2, E and G). This non-monotonic pattern cannot be explained by a turnover model based on Cx36 replacement alone.

### Cx36 plaque molecular dynamics are uncoupled from turnover

The temporal profile of the fluorescence decrease was region dependent. The time to minimum fluorescence, t_min_, was significantly longer in V1 than in MEC after accounting for recovery half-time and post-bleach degree (Fig. 3, A and B).

**Fig. 3.**
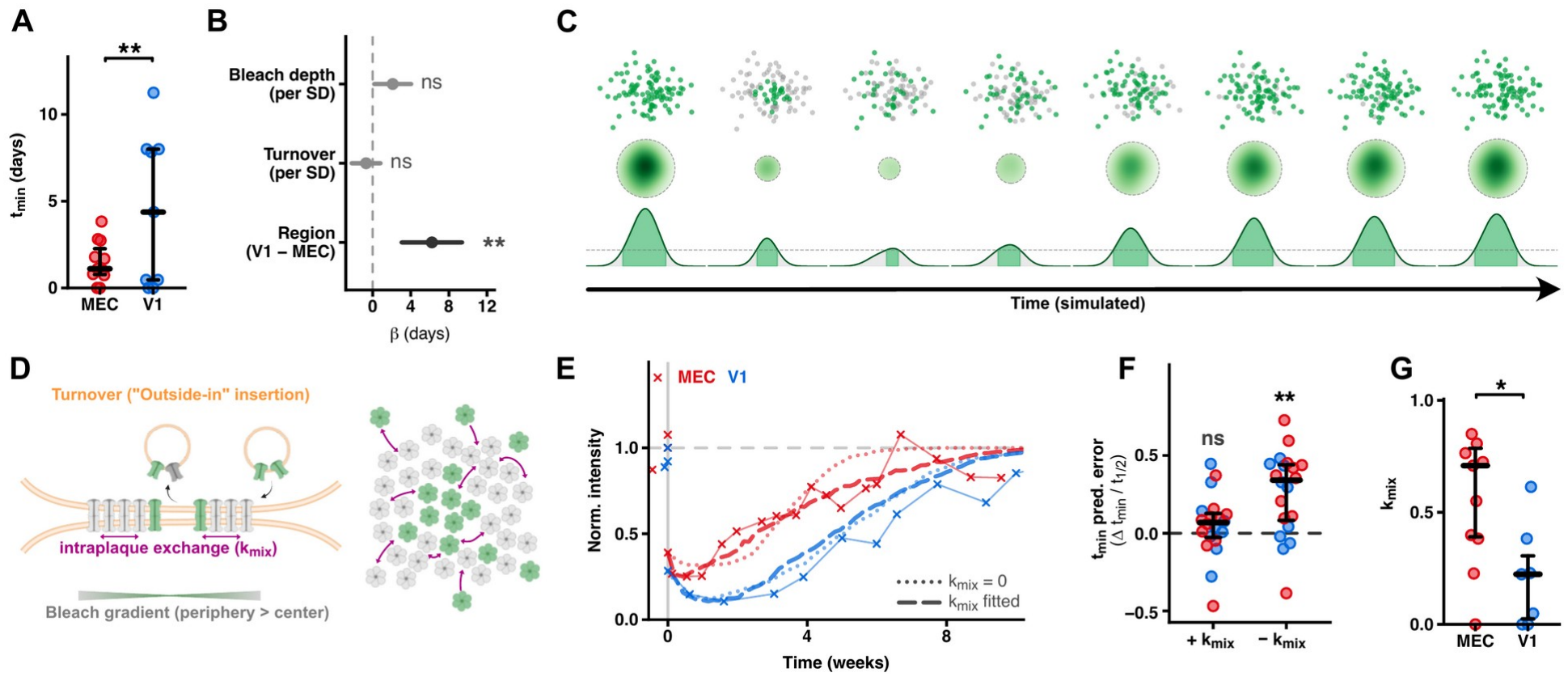
Computational FRAP modeling separates molecular plaque dynamics from Cx36 turnover. (**A**) Drop duration, t_min_, in MEC and V1. Each dot, one session (MEC, *n* = 11; V1, *n* = 9). Bars, median ± interquartile range (medians: MEC 1.1 d, V1 4.4 d). Linear mixed-effects model (LMM): t_min_ ∼ I_post_ + region + t_1/2_ + (1|mouse). \*\**P* = 0.002 for region. (**B**) Regression coefficients of the same model, with drop duration counted from the first post-bleach scan (days; bleach depth, I_post_, and turnover, t_1/2_, per SD). Points, coefficient estimates; error bars, 95% confidence intervals. Region, \*\**P* = 0.002; I_post_, *P* = 0.055; t_1/2_, *P* = 0.32. (**C**) FRAP simulation workflow. Each dot represents one connexon. Top row, connexon state in the simulated plaque; middle row, Gaussian-filtered signal approximating the two-photon point-spread function; bottom row, background-subtracted intensity used for measurement. Columns show pre-bleach, immediate post-bleach, and successive recovery time points. (**D**) Schematic of the spatial FRAP model. The model incorporates three features: an assumed non-uniform bleach profile, with peripheral connexons bleached more strongly than central connexons; outside-in turnover, with new connexons added at the plaque periphery and removed from the center; and intraplaque exchange at rate k_mix_. Green, fluorescent Cx36; gray, bleached Cx36. Magenta arrows indicate molecule exchange. (**E**) Example recovery traces from one MEC session and one V1 session. Thin lines, raw traces; dashed lines, model fits with k_mix_ estimated from the recovery phase only; dotted lines, model predictions without intraplaque exchange (k_mix_ = 0). Estimated k_mix_ values: MEC, 0.55; V1, 0.05. (**F**) Drop prediction error, defined as simulated minus observed t_min_, normalized by session turnover half-time. Each dot, one session, colored by region. Bars, median ± interquartile range. One-sample Wilcoxon signed-rank test against zero (*n* = 20 sessions, including 2 without an observable drop). The prediction error of the model including k_mix_ was not detectably different from zero (median error 0.07 half-times; *P* = 0.12), whereas the model without k_mix_ predicted the drop too late (median error 0.34 half-times; *P* = 0.002). (**G**) Intraplaque exchange parameter k_mix_ in MEC and V1, estimated from the recovery phase only in sessions with an observable intensity drop (18 of 20 sessions; see Materials and Methods). Each dot, one session (MEC, *n* = 11; V1, *n* = 7). Bars, median ± interquartile range. Linear mixed-effects model with mouse as random intercept. \**P* = 0.017.

We designed a computational FRAP model incorporating outside-in connexon turnover, with peripheral addition and central removal as proposed for connexin plaques (*24*, *35–37*), together with an assumed radial bleach gradient, with greater effective bleaching at the periphery than at the center. This was considered to account for putative dense clustering of GFP-tagged membrane proteins resulting in concentration-dependent self-quenching and nonlinear fluorescence (*38*, *39*).

To account for the observed timing of the decrease, an intraplaque exchange rate, k_mix_, was added to the model (Fig. 3, C to E). Although k_mix_ was estimated from the recovery phase only, adding this parameter improved model performance and provided the best fit to the experimental data (fig. S3, F and H). Without k_mix_, the predicted t_min_ was significantly later than the measured value (Fig. 3, E and F).

Consistent with the faster t_min_ in MEC, estimated k_mix_ was higher in MEC than in V1 (Fig. 3G) and varied independently of turnover and post-bleach degree within regions (fig. S3C). Thus, the temporal profile of Cx36 FRAP could not be explained by slow molecular renewal alone and was consistent with an additional region-dependent intraplaque process within persistent plaques.

### Visual deprivation rapidly and reversibly modulates electrical coupling without detectable changes in Cx36 plaques

Our longitudinal measurements revealed Cx36 turnover over weeks under baseline conditions, which was considerably slower than the minutes-to-hours trafficking or turnover reported previously (*23*, *24*). At the same time, there is evidence for rapid regulation of electrical coupling through activity- and phosphorylation-dependent mechanisms (*22*, *25*, *27*, *28*, *40*). Thus, we wondered whether such fast regulation also occurs in the adult cortex under physiological conditions. To test this, we focused on V1, where Cx36 plaques showed the highest baseline stability. Mice were exposed to complete darkness for defined durations, and electrical coupling was subsequently measured between interneurons in acute V1 slices (Fig. 4, A and C). GAD-EGFP and PV-EGFP reporter mice were used to facilitate targeted recordings from interneurons, which were classified according to their electrophysiological properties (Fig. 4B).

**Fig. 4.**
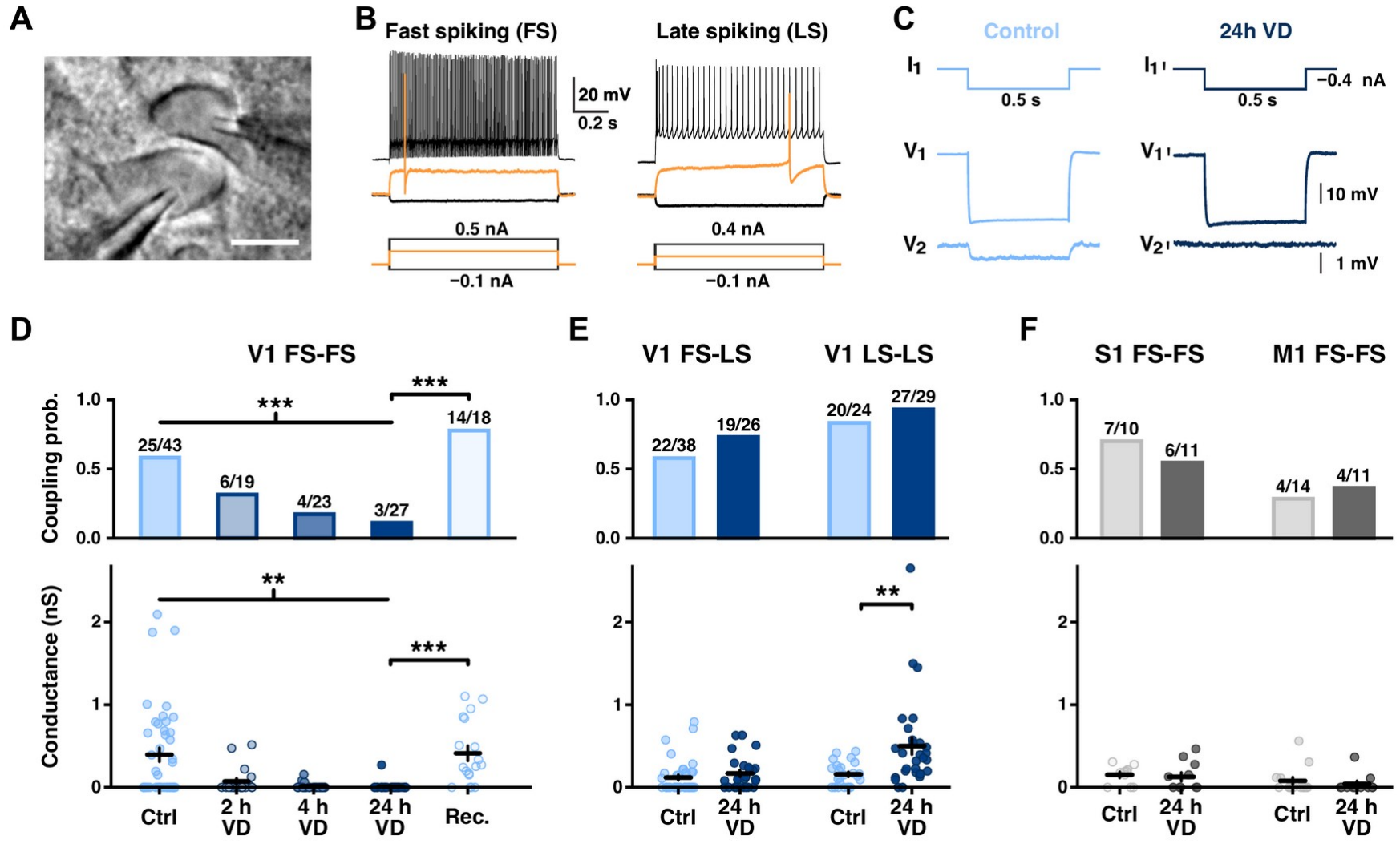
Visual deprivation alters Cx36-mediated interneuron coupling. (**A**) Differential interference contrast image showing two patched neurons in layer II/III. Scale bar, 10 µm. (**B**) Intrinsic firing patterns of fast-spiking (FS) and late-spiking (LS) interneurons. Orange traces, threshold responses; black traces, suprathreshold and hyperpolarizing responses. Current protocols are shown below. Scale bars, 20 mV, 0.2 s. (**C**) Representative paired recordings from a coupled control pair (I₁, V₁, V₂) and an uncoupled pair after 24 h visual deprivation (VD; I₁’, V₁’, V₂’). Scale bars, 0.5 s, 10 mV (V₁), 1 mV (V₂). (**D** to **F**) Coupling probability (coupled/total pairs, top) and junctional conductance (bottom) for V1 FS-FS pairs (D), V1 FS-LS and LS-LS pairs (E), and S1/M1 FS-FS pairs (F). Rec., recovery after 4 h of light re-exposure following VD. Numbers above bars, coupled/total pairs. Mean (horizontal mark) ± SEM (vertical line). Cochran–Armitage trend test (D, probability); Jonckheere–Terpstra trend test (D, conductance); Fisher’s exact test and Wilcoxon rank-sum test for pairwise comparisons (D to F); Holm correction across all tests in D to F. Long brackets, trend tests; short brackets, pairwise tests. \*\**P* < 0.01; \*\*\**P* < 0.001. Logistic regression of coupling probability (control vs 24 h VD) tested whether deprivation affected V1 FS-FS, FS-LS and LS-LS pairs differently (E; pair type × deprivation interaction, *P* = 1.4 × 10⁻⁴) and FS-FS pairs in V1, S1 and M1 differently (F; region × deprivation interaction, *P* = 0.028).

Electrical coupling between fast-spiking (FS) interneurons decreased progressively with the duration of dark exposure, both in coupling probability and junctional conductance (Fig. 4D). In contrast, late-spiking (LS) interneuron pairs (LS-LS) exhibited increased junctional conductance after 24 h of dark exposure, but unaltered coupling probability. FS-LS pairs showed no significant change in either measure (Fig. 4E). Dark exposure therefore produced cell-type-specific effects rather than a uniform reduction across all interneuron classes. The reduction in FS-FS coupling was reversible: 4 h of re-exposure to light significantly reversed the 24-h dark-exposure effect regarding both coupling probability and conductance. The response was regionally restricted, because neither coupling probability nor junctional conductance in FS-FS pairs changed in primary somatosensory (S1) or motor cortex (M1) after visual deprivation (Fig. 4F).

We next asked whether the coupling changes were accompanied by detectable alterations in the underlying plaques. Cx36-EGFP plaques were repeatedly imaged in awake mice over about 4 h under three conditions: continued normal visual exposure, transition from normal visual conditions to complete darkness, and re-exposure of dark-adapted mice to 40 Hz visual stimulation, a frequency used for visual gamma entrainment (*41*). Plaque size, fluorescence intensity and net plaque change did not differ significantly between the three imaging conditions (fig. S4). Thus, rapid and reversible changes in electrical coupling occurred without detectable changes in Cx36 plaques. Functional plasticity can therefore occur in otherwise preserved electrical synapses on a fast timescale involving mechanisms other than Cx36 turnover.

### Cx36 plaques are rapidly and selectively dismantled after partner loss

The greater within-plaque variability in MEC indicated that electrical contacts can undergo structural change. We therefore considered whether such changes might relate less to rapid adjustment of coupling strength, but rather reflect changes in the underlying connectivity itself. To test this directly, we examined the fate of Cx36 plaques after targeted ablation of one neuron associated with these junctions, a perturbation that necessarily disrupts the pre-existing cellular connection.

Targeted two-photon phototoxic ablation of single PV^+^ interneurons in V1 permitted longitudinal imaging of neighboring dendrites and plaques. Cx36-EGFP plaques associated with dendrites of the targeted neuron were identified before ablation and were followed up together with plaques not associated with the ablated cell (Fig. 5, A and B). Within 1 to 2 days, a median of 65% of plaques initially associated with the ablated neuron were no longer detectable, whereas almost none were lost on unaffected dendrites (Fig. 5, C to E).

**Fig. 5.**
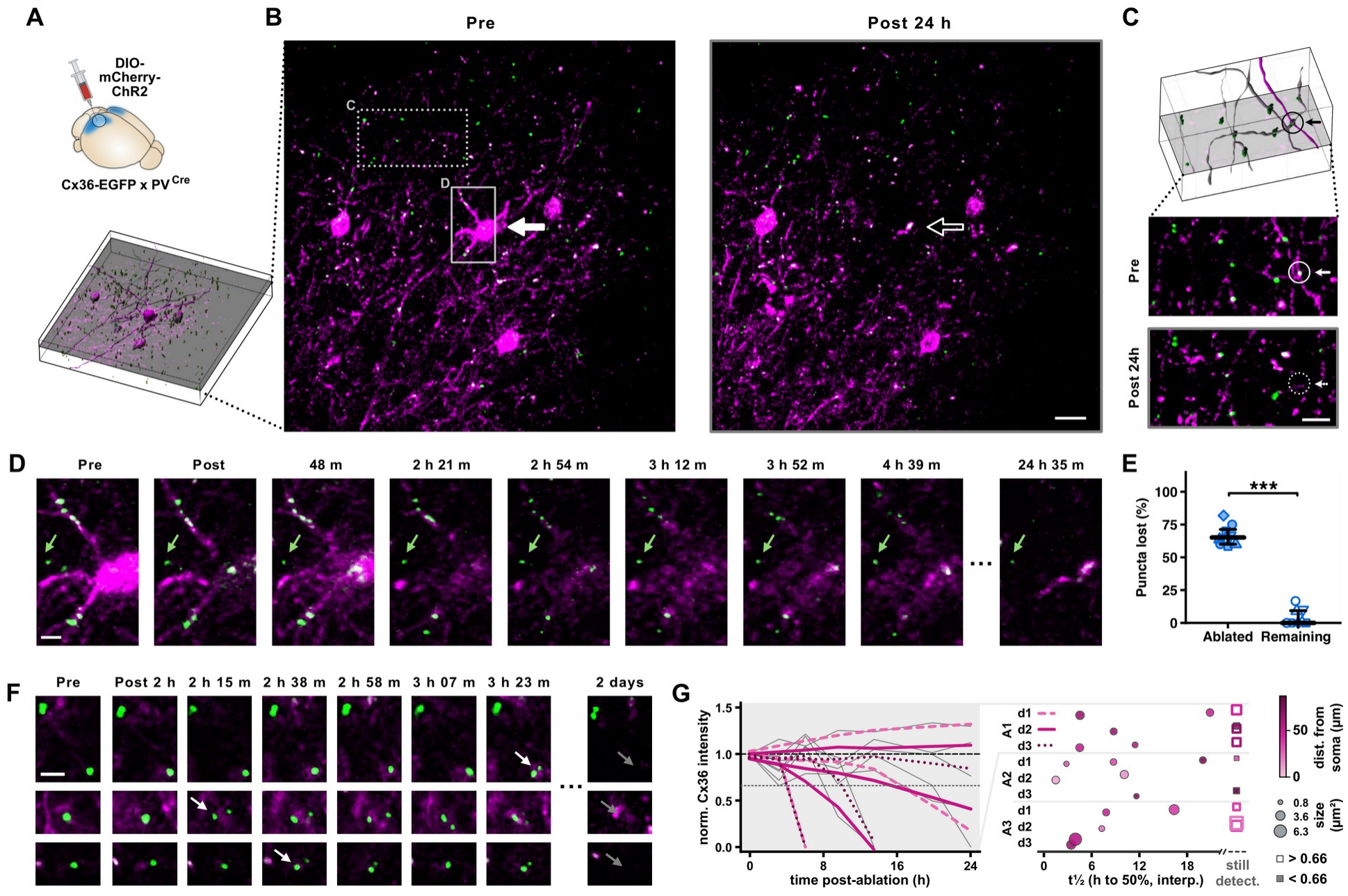
Cx36 plaques are rapidly and selectively dismantled after targeted ablation of a coupled neuron. (A) Top: schematic of the experimental paradigm. PV-Cre × Cx36-EGFP mice received a V1 injection of AAV-DIO-mCherry-ChR2 before cranial-window implantation. Bottom: two-photon volumetric imaging of primary visual cortex in a PV-Cre × Cx36-EGFP mouse, with reconstructions of the targeted neuron (magenta), neighboring neurons (gray), and Cx36-EGFP puncta (green). Gray plane, field shown in B. (B) *In vivo* two-photon images before and 24 h after targeted ablation of a single PV⁺ neuron. Filled arrow, targeted neuron; open arrow, its position after ablation. Boxes, regions shown in C (dotted) and D (solid). Scale bar, 20 µm. (**C**) Top: reconstructed morphological model showing a dendrite of the ablated neuron (magenta) and dendrites of non-ablated neighboring cells (gray), with Cx36 puncta (green) at contact sites. Middle and bottom: magnified images from B before and after ablation. The Cx36 plaque at the contact site with the ablated dendrite is lost (circle), whereas plaques at non-ablated dendrites are preserved. Scale bar, 10 µm. (**D**) Time-lapse images from the same cell as in B after ablation. Green arrow, a surviving punctum outside the ablated cell. Scale bar, 5 µm. (**E**) Percentage of Cx36 puncta lost on ablated versus remaining dendrites. Each symbol, one ablation experiment (n = 8 experiments from 5 animals, A1 to A5; symbol shape denotes the animal); filled, ablated; open, remaining dendrites. Black, median ± interquartile range. Binomial generalized linear mixed model on puncta counts (lost vs retained; dendrite class as fixed effect, animal and experiment as random effects), likelihood-ratio test; ***P < 0.001. (**F**) Time course from a mouse imaged at shorter intervals after ablation, showing progressive fragmentation of a Cx36 plaque before disappearance (white arrows). Gray arrows, the same position at 2 days, when the signal was absent. Scale bar, 5 µm. (**G**) Left: normalized Cx36-EGFP intensity of individual puncta from animal A1 (*n* = 9 puncta) over 24 h after ablation. Color and line style together denote the dendrite (d1, d2, d3; key at right); thin gray lines, raw traces beneath each smoothed line. Dashed horizontal line, pre-ablation baseline; dotted line, reduction threshold (0.66 of baseline). Right: summary of all tracked puncta from three ablated neurons (A1 to A3, *n* = 25 puncta), grouped by dendrite. x axis, time to half-signal, estimated by linear interpolation at 50% of baseline; puncta that never fell below detection are placed past the axis break (“still detect.”). Marker color, distance from the soma; marker area, punctum size. Filled circle, punctum no longer detectable; filled square, still detectable but reduced below 0.66 of baseline; open square, still detectable at or above 0.66. Within- versus between-dendrite trajectory distance was compared with dendrite labels permuted within each animal (20,000 permutations, one-sided); distance from the soma and punctum size, z-scored within animal, were related to the time to half-signal by Spearman correlation (*n* = 16 puncta that fell below detection). Distance from the soma, ρ_s_ = −0.01, P = 0.98; punctum size, ρ_s_ = −0.15, P = 0.58; dendrite permutation test, P = 0.51.

In some plaques, fluorescence underwent splitting into spatially separated components before the plaque became undetectable (Fig. 5F), whereas neighboring plaques stayed comparatively stable. Plaques on a given dendrite belonging to the ablated cell declined with markedly different kinetics: some fragmented and disappeared within hours, others kept distinct fluorescent components for far longer (Fig. 5G). This indicates that their respective partner hemichannels in the non-ablated cell are also involved in this process. In the three ablated neurons the time to half-signal was unrelated to the distance of plaques from the soma, their size, or whether they were located on the same or on different dendrites (Fig. 5G). Thus, Cx36 plaques that persist for months under baseline conditions can be dismantled rapidly and selectively following loss of a coupled neuron.

## Discussion

Our findings show that structural persistence, Cx36 turnover and functional coupling at cortical electrical synapses operate on markedly different timescales. Individual Cx36 plaques, reflecting electrical contacts between interneurons, persisted for months and exhibited region-specific slow protein turnover of 2–6 weeks. Yet electrical coupling changed within hours without detectable plaque modification. However, plaques could be dismantled rapidly upon loss of a coupled neuron.

The slow turnover of cortical Cx36 was unexpected. Junctional Cx36 has a reported half-life of 3.1 h in heterologous cells, and rapid Cx35/36 trafficking occurs at the teleost Mauthner-cell synapse (*23*, *24*). Our findings revealed a markedly different timescale of connexin turnover in the adult mammalian cortex, extending from hours to weeks.

The non-monotonic FRAP trajectories further indicate that slow turnover is compatible with faster local reorganization within plaques. Indeed, our model reproduced the timing of the trajectories better when an intraplaque exchange process was included. Although our results corroborate *in vitro* data (*23*, *42*, *43*) allowing inferences on intraplaque changes, the differential region-dependent kinetics of this process point towards a more complex scenario *in vivo*, highlighting that this property of Cx36 assemblies is also not invariant but subject to regulation.

Importantly, plaque stability and Cx36 dynamics were region dependent. Compared with V1, MEC plaques were approximately 1.2-fold larger in diameter, fluorescence fluctuations among persistent plaques occurred 3.4-fold more frequently, turnover was 2.6-fold faster, and estimated intraplaque exchange was approximately threefold higher. Thus, the balance between stability and flexibility of Cx36-containing gap junctions is not to be sought in the intrinsic property of Cx36 itself, but is regulated region-specifically, akin to what was demonstrated for PSD-95 and other proteins in chemical synapses (*4*, *6*). Furthermore, the greater structural variability, faster turnover and greater estimated intraplaque exchange in MEC suggest more variable gap junction-mediated connectivity, which may reflect experience-dependent adaptability of entorhinal circuits (*44*).

Long-term persistence is not unique to electrical synapses, but was demonstrated for chemical synapses as well. For instance, dendritic spines were reported to remain stable for months despite changes in their molecular composition (*45*, *46*), and AMPA receptors were shown to be recruited to or removed from persisting spines during visual deprivation (*47*). Of note, Cx36-containing electrical synapses remained unchanged following visual deprivation, despite substantial functional changes in coupling strength. Together, these observations reveal distinct mechanisms of experience-dependent synaptic adaptation.

Visual deprivation revealed that this form of functional plasticity is highly specific, namely it is region restricted, occurring in V1 but not S1 or M1, cell-type specific, and is reversible after light re-exposure. Rapid regulation through phosphorylation, gating and activity-dependent mechanisms is well established in retinal, acute and heterologous preparations (*21*, *22*, *25–28*, *40*, *48*). Although structural and functional measurements were obtained in different animals, the absence of detectable plaque changes during visual deprivation, together with a several weeks lasting turnover measured *in vivo* makes molecular replacement an unlikely explanation (*23*).

In spite of long-term plaque stability, rapid structural changes occurred within 1 to 2 days following ablation of one neuron in a pair of coupled cells, while neighboring plaques were preserved. Although the two apposed membranes could not be optically resolved, plaques associated with a given ablated dendrite followed distinct trajectories, arguing against a uniform degeneration-associated loss. We therefore conclude that long-lived Cx36 plaques can be selectively dismantled on a timescale far faster than baseline turnover when the underlying cellular connection is not required anymore. The observed fragmentation is consistent with annular gap junction processing described in other connexin systems (*49*).

Theoretical models of memory can separate slowly changing from rapidly adjustable variables to preserve established structure while retaining flexibility (*50*). The persistence of an electrical contact may have an analogous role by indicating the sites of possible interactions, while faster mechanisms determine the effective strength. Whether plaque persistence or plaque size constrains the range over which coupling can vary is now experimentally testable.

Longitudinal Cx36 imaging provides a baseline for following the electrical component of interneuron connectivity during development, experience, aging and disease. Combined with FRAP and electrophysiology, it allows to distinguish altered channel state from molecular turnover, contact formation or loss, and plaque dismantling. More generally, the results reveal a scenario in which neural circuits can preserve connectivity without rendering synaptic strength rigid: electrical contacts can remain long-lived while the strength of coupling remains rapidly adjustable. Together, our findings establish a framework in which electrical synapses are regulated by plasticity at multiple levels, with rapid changes in functional coupling superimposed on slower structural remodeling.

## Acknowledgments

We thank Dr. Damir Krunic and the Light Microscopy Facility of the German Cancer Research Center (DKFZ) for advice on image analysis and software access, and the animal facility at the Interfaculty Biomedical Facility of the University of Heidelberg. We thank Dr. Antonio Caputi for insightful discussion and inspiring feedback, Dr. Elke Fuchs for her help with mouse breeding and Ulla Amtmann for help with genotyping.

## Author contributions

M.W. and H.M. conceived the study. M.W. and J.K. developed the experimental methodology and the analysis code. M.W. developed the biophysical model. M.W., N.K.H., and K.H. performed the two-photon imaging experiments and analyzed the imaging data. D.E.K. performed the electrophysiological experiments, and D.E.K., K.H., and Y.-C.L. analyzed the electrophysiological data. L.K.P. performed the electron microscopy under the supervision of A.K. M.W. performed the statistical analyses. T.K. provided imaging infrastructure. M.W., N.K.H., and H.M. wrote the manuscript with input from all authors. H.M. supervised the study and provided resources and funding.

## Data, code, and materials availability

All data needed to evaluate the conclusions in the paper are present in the paper and/or the supplementary materials. Analysis code, including the stochastic FRAP model, will be made publicly available at GitHub and archived at Zenodo (*51*). Processed data will be made publicly available at Dryad (*52*); two-photon imaging data will be deposited in a public repository upon publication. Cx36-EGFP mice were described previously (*29*) and are available from the authors upon request.

## Supplementary Materials

### Materials and Methods

#### Animals

Experiments used the Cx36-EGFP reporter mouse line, a BAC transgenic line expressing C-terminally EGFP-tagged Cx36 (*29*, *31*). For cell-type-specific labeling and targeted ablation of parvalbumin-positive interneurons, Cx36-EGFP mice were crossed with PV-Cre mice (B6;129P2-Pvalb^tm1(cre)Arbr^/J; *53*). Slice electrophysiology used GAD-EGFP mice (B6.Cg-Gad1^tm1Tama^; *54*) and PV-EGFP mice (B6.Cg-Tg(Pvalb-EGFP)1Mony; *14*). Two-photon imaging experiments used 29 Cx36-EGFP mice (24 male, 5 female). Where possible, the same mice were imaged in more than one paradigm (long-term imaging, FRAP and awake imaging), which reduced the number of animals in line with the 3R principles.

Animals were housed at 22 ± 2°C and 55 ± 10% relative humidity under a 12-h light/dark cycle, with food and water available ad libitum. Visual-deprivation experiments were performed under the dark-housing conditions described below.

All procedures were approved by the Regional Council of Karlsruhe (35-9185.81/G-55/16, 35-9185.81/G-131/19, and 35-9185.81/G-65/24) and conducted in accordance with the German Animal Protection Act and European Directive 2010/63/EU.

#### Perfusion and confocal imaging

Fixed-tissue regional mapping of Cx36-EGFP plaque density and size was performed in four male Cx36-EGFP mice aged 7.1–12.7 weeks at perfusion.

Mice were deeply anesthetized by intraperitoneal injection of 1 mL of a ketamine/xylazine mixture prepared from ketamine stock solution (100 mg/mL; 12% v/v) and xylazine stock solution (20 mg/mL; 8% v/v) in sterile saline, yielding final concentrations of 12 mg/mL ketamine and 1.6 mg/mL xylazine. Mice were then transcardially perfused with 4% paraformaldehyde (PFA) in phosphate-buffered saline (PBS). Brains were post-fixed overnight at 4°C, embedded in 4% agarose, and sectioned at 50 µm using a vibratome (VT1000S, Leica Microsystems). Sections were counterstained with DAPI (Invitrogen, D1306; 1:10,000), and native EGFP fluorescence was imaged without antibody amplification.

DAPI images used for anatomical orientation and cortical-depth annotation were acquired separately using 405-nm excitation immediately before acquisition of the corresponding high-resolution stacks. High-resolution confocal z-stacks for plaque-density and size quantification were acquired on a Zeiss LSM700 microscope using ZEN 2010 software (Carl Zeiss) and a Plan-Apochromat 63×/1.40 oil objective. Images were acquired with a lateral pixel size of 0.099 × 0.099 µm, a z-step of 1.0 µm, and 35 optical sections. EGFP and red-channel autofluorescence were excited using 488- and 555-nm laser lines, with emission collected below 549 nm and above 560 nm, respectively. Overview images were acquired using an EC Plan-Neofluar 5×/0.16 objective at a lateral pixel size of 1.25 µm.

#### Plaque quantification

Cx36-EGFP puncta were detected with a self-calibrating automated pipeline (fig. S1, A to C). A dataset-wide background reference, bg_ref_, was computed as the median of the per-z-stack 95th percentile of green fluorescence across all confocal z-stacks. Each z-stack was rescaled so that its 95th percentile matched bg_ref_, normalizing for acquisition-to-acquisition variation in laser power and tissue depth.

The detection threshold was set at 1.66 × bg_ref_, where the rescaled green-channel complementary cumulative distribution function departs from the log-linear background decay in all three regions (fig. S1B). Suprathreshold voxels were grouped into 3D connected objects, so that a punctum spanning several z-slices was counted once. Objects were retained if they had at least 20 voxels, corresponding to an apparent diameter of ≥0.25 µm, just above the lateral diffraction limit. Plaque density was the number of puncta per image divided by the imaged tissue volume (tissue area × stack depth). Tissue area was measured on the DAPI image of each field, which was divided into nucleus-dense (>50% of the maximum DAPI intensity), nucleus-poor (10–50%) and tissue-free (≤10%) regions. The nucleus-dense area was used for MEC and V1, and the nucleus-poor area for Cb, where Cx36 was imaged in the molecular layer, which contains few nuclei. Plaque diameter was the equivalent diameter of each punctum in the z-slice with the largest cross-sectional area, averaged per hemisphere.

To exclude age-related lipofuscin, which has detectable fluorescence in both channels and, unlike EGFP, is bright in the red channel, a per-z-stack channel-asymmetry ratio was computed as the green-channel background-to-peak ratio divided by the corresponding red-channel ratio:

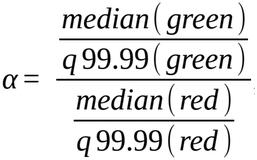

where q99.99 denotes the 99.99th percentile. A punctum was retained only if its normalized green intensity exceeded α × its normalized red intensity. The value of α was set separately for each region at the 25th percentile of the empirical asymmetry distribution across hemispheres. Regional differences in plaque density and apparent diameter were robust to varying α across a broad range, indicating that the main statistical conclusions were not driven by the chosen lipofuscin-exclusion threshold (fig. S1C).

To show how plaques were distributed across cortical layers, plaque density and diameter were measured as a function of distance from the pia. Cortical depth was estimated by projecting each punctum onto a manually annotated depth axis defined in the co-acquired DAPI channel, with the pia used as the zero-depth reference. Approximate laminar boundaries from the literature (V1: 100, 320 and 420 µm (*55*); MEC: 60, 160, 350 and 500 µm, after the Allen Mouse Brain Atlas; all below the pia) are shown in fig. S1D to indicate which layers the depth bins cover. For the depth profiles, only the first 10 z-slices (1-µm steps) of each stack were analyzed, so that every image contributed the same tissue depth. Plaque density (plaques per 10⁴ µm³) was calculated in 20-µm depth bins as the number of puncta in a bin divided by the tissue volume of that bin. Each punctum was assigned to the bin containing its centroid. Bins at the tissue edge contain little tissue and give unstable densities, so within each image (one hemisphere), bins with less than 30% of the tissue area of that image’s largest bin were excluded, and depths covered by at least 6 of the 8 hemispheres of a region (0–460 µm) are shown (fig. S1D).

#### Immunogold electron microscopy and plaque-diameter measurement

Seven-week-old male mice (n = 2) from the Cx36-EGFP transgenic line were anesthetized with a ketamine/xylazine mixture (ketamine, 100 mg/mL, 12%; xylazine, 20 mg/mL, 8%) and transcardially perfused with 0.9% saline for approximately 30 s, followed by 100 mL of fixative containing 4% paraformaldehyde (PFA) and 0.1% glutaraldehyde (GA). Brains were removed and cut into 50-µm-thick sagittal sections. Sections containing cerebellum, medial entorhinal cortex (MEC) and the primary visual cortex were processed for EM immunolabeling.

Briefly, sections were cryoprotected in sucrose solution and rapidly frozen in liquid nitrogen to enhance membrane permeabilization. Sections were thawed at room temperature and washed three times in Tris-buffered saline (TBS). They were then blocked for 45 minutes in 10% normal goat serum in TBS and incubated for two nights at 4°C in 1–2 µg/mL guinea pig anti-GFP antibody (Synaptic Systems, product number: 132005). After several washes in TBS, sections were incubated overnight at 4°C with anti-guinea pig secondary antibody conjugated to 1.4 nm immunogold particles (Nanoprobes, product number: 2054).

Sections were washed in TBS, followed by phosphate-buffered saline (PBS), and fixed in 1% GA in PBS for 10 minutes. After rinsing for 1 min in Milli-Q water, sections were subjected to silver enhancement using an intensification kit (Nanoprobes). Sections were then postfixed for 40 minutes in 1% osmium tetroxide in 0.1 M phosphate buffer (PB), followed by incubation for 35 min in 1% uranyl acetate in 50% ethanol. Sections were further dehydrated through a graded ethanol series (60%, 70%, 80%, 90%, 100%; 10 min each), followed by 10 min in propylene oxide. For embedding, sections were infiltrated overnight with Durcupan resin, flat-embedded in glass slides, and then placed in an oven at 60°C for 2–3 nights for resin curing. Serial ultrathin sections (70 nm) were cut using an ultramicrotome (Leica) and counterstained with 1% lead citrate for 2 minutes. EGFP immunogold labeling was examined using a transmission electron microscope (JEOL) and labeled gap junctions were analyzed across a short series of 3 to 4 consecutive sections. Plaque diameter was estimated in Reconstruct software (*56*) by measuring the distance between the two most distant points of connexin-GFP labeling along the longest axis of visualized gap junctions in single sections. Gap junctions were identified by their ultrastructural characteristics, including a prominent electron-dense line and closely apposed membranes. In total, 17 plaques were measured (Cb 6, MEC 6, V1 5), with sections from the 2 mice pooled.

#### Cranial windows and prism implants for chronic two-photon imaging

For chronic *in vivo* two-photon imaging of primary visual cortex (V1), a cranial window was implanted over V1 following standard procedures (*57*); for optical access to the medial entorhinal cortex (MEC), a microprism was implanted to redirect the imaging axis to the medially located MEC (*58*). Mice received carprofen (10 mg/kg, in sweetened drinking water) 24 h before surgery. Deep anesthesia was induced by intraperitoneal injection of medetomidine (0.5 mg/kg), fentanyl (0.05 mg/kg) and midazolam (5 mg/kg) (*59*), with additional carprofen (5 mg/kg, s.c.) and dexamethasone (2 mg/kg, i.m.) before incision. Animals were maintained under continuous oxygen (0.8–1 L/min) and secured in a stereotaxic frame.

A circular craniotomy (∼3 mm diameter) was made over the region of interest: for MEC, centered 3.3 mm to the left of the midline and 0.75 mm posterior to the transverse sinus; for V1, a 3-mm craniotomy was centered 2.3 mm to the right of lambda and positioned so that the posterior edge of the window was tangential to the transverse sinus. The dura was carefully removed (Dumont #5SF forceps). For MEC, a 1.5 × 1.5 mm microprism (IMM Photonics) was affixed to a 3-mm coverslip (thickness #0) with UV-cured Norland Optical Adhesive 81. The implantation approach was adapted from previous microprism procedures (*58*). The prism was positioned with mirror side on the brain and its anterior edge adjacent to the transverse sinus and then advanced anteriorly while being gently rotated into the fissure, rather than inserted by vertical pressure from above. For V1, the window was placed directly onto the cortex. Both the cranial window and the microprism assembly were sealed with light-curable dental composite (Gradia Direct Flo, GC Dental), with the prism held in position by a glass pipette during sealing. After sealing the cranial window or microprism assembly, a custom 3D-printed cranial crown was fixed to the skull with dental cement for subsequent head fixation. Anesthesia was reversed with naloxone (1.3 mg/kg), flumazenil (0.5 mg/kg) and atipamezole (2.5 mg/kg); postoperative analgesia consisted of carprofen (10 mg/kg, oral) for 2 days, with dexamethasone (2 mg/kg, i.m.) for up to 3 days if required. After recovery, animals were habituated before longitudinal imaging.

#### *In vivo* two-photon microscopy

*In vivo* imaging was performed using a two-photon microscope (TriM Scope II, LaVision BioTec) equipped with photomultiplier-tube detectors, a galvanometric scanner, and a piezoelectric objective scanner. Fluorescence was separated using a 565-nm dichroic mirror and collected through a 535 ± 70-nm bandpass filter for EGFP and a 590-nm long-pass filter for red fluorescence. Excitation was provided by a mode-locked Ti:sapphire laser (Chameleon Ultra II, Coherent) tuned to 960 nm for imaging Cx36-EGFP plaques. Medial entorhinal cortex (MEC) was imaged using a 16× water-immersion objective (N16XLWD-PF, numerical aperture 0.8; Nikon), and primary visual cortex (V1) using a 25× water-immersion objective (N25X-APO-MP, numerical aperture 1.10; Nikon). Images were acquired over a 14-bit intensity range.

Initial laser power and detector settings were chosen such that plaque fluorescence covered approximately 20% of the available gray-value range. This provided sufficient intensity resolution to distinguish individual plaques while avoiding saturation and limiting excitation power during repeated imaging. Laser power at the sample ranged from 60 to 100 mW. Acquisition settings were subsequently kept constant across sessions whenever possible. Laser power was increased only when fluorescence declined substantially, with the aim of restoring a gray-value range comparable to that of preceding sessions.

#### Chronic anesthetized two-photon imaging

Long-term imaging was performed in 13 Cx36-EGFP mice, comprising 6 mice imaged in V1 and 7 mice imaged in MEC. Cranial-window or microprism implantation was performed at 10–15 weeks of age, and imaging began at a median age of 20 weeks (range, 14–34 weeks).

Mice were induced with 6% isoflurane in 100% O₂ and maintained at 1–1.5% isoflurane during imaging. Ophthalmic ointment was applied to prevent corneal drying, and the cranial window was cleaned before imaging. Animals were head-fixed on a custom imaging platform with an integrated heating pad. Translational and rotational alignment of the cranial window perpendicular to the optical axis was achieved using the CrownLeveler system (MaJn-Lab UG). Respiratory rate was monitored continuously using an infrared camera. Individual imaging sessions typically lasted 20 –40 min.

For longitudinal imaging, mice were imaged once or twice per week for up to seven months, beginning at least four weeks after cranial-window or microprism implantation and at an age of at least 10 weeks. V1 imaging volumes were acquired in cortical layer 2/3, typically 150–250 µm below the pial surface. MEC imaging volumes were acquired approximately 100–150 µm below the tissue surface, corresponding predominantly to layer 2.

After selection of an imaging position, an overview stack centered on the high-resolution field was acquired over an area of 450 × 450 µm in V1 or 680 × 680 µm in MEC. The depth of the imaging volume relative to the tissue surface was recorded. The objective was then moved to the surface, and an epifluorescence image of the local vascular pattern was acquired as a reference for subsequent sessions.

At each subsequent session, the surface vascular pattern was first matched to the reference epifluorescence image. The objective was then advanced to the recorded depth, and the overview stack was aligned using stable structural landmarks, including dark profiles produced by penetrating blood vessels within the fluorescent tissue. These landmarks were particularly useful in fields without fluorescently labeled cells. The field was then magnified, and the spatial arrangement of individual Cx36-EGFP plaques was matched to the preceding session to reproduce the same xy field of view and z-stack position.

High-resolution imaging fields measured 160–250 µm in the xy plane (most V1 fields, 200 µm; MEC, 250 µm). Images were acquired with a pixel size of approximately 0.16–0.17 µm/pixel at a constant line time of ∼1 ms (pixel dwell time, 0.65–0.99 µs). Z-stacks spanning 40–50 µm were acquired at 1-µm intervals.

#### Fluorescence recovery after photobleaching

FRAP imaging was performed in 19 Cx36-EGFP mice; the sessions retained for analysis came from 14 of them, eight imaged in MEC and six in V1. Eight of these 14 mice were also imaged in the long-term dataset. Cranial-window or microprism implantation was performed at 10–15 weeks of age, and FRAP imaging began at a median age of 20 weeks (range, 16–34 weeks). The FRAP experiments were embedded within the chronic longitudinal imaging experiments and used the same imaging and relocation procedures. Photobleached plaques were excluded from the longitudinal plaque-stability dataset.

For each experiment, pre-bleach z-stacks were acquired using the same parameters as for chronic longitudinal imaging. One or two Cx36-EGFP plaques near the center of the imaging field were selected, each positioned within its own 5 × 5 µm bleaching region spanning the plaque volume. Photobleaching was performed using two consecutive scanning protocols. The first used a pixel size of 0.08 × 0.08 µm, an axial step of 2 µm, a pixel dwell time of 3.23 µs, and repeated scanning at 8.3 Hz for 100–200 frames. The second used a pixel size of 0.25 × 0.25 µm, an axial step of 2 µm, a pixel dwell time of 9.68 µs, and repeated scanning at 11.2 Hz. For bleaching, laser power at the sample was increased by approximately 20 mW above the imaging power. The two bleaching protocols were repeated two to three times at 1-min intervals until a clear reduction in plaque fluorescence was obtained.

An immediate post-bleach z-stack was acquired using the same parameters as the pre-bleach stack. Some mice were imaged for up to 1 year, but for consistency recovery was analyzed for up to 24 weeks after bleaching (median, 11 weeks) at intervals determined by the longitudinal imaging schedule; the exact sampling times are shown in the corresponding plots. The bleached plaque and surrounding reference plaques were relocated at each session using the same hierarchical relocation procedure described above.

#### Awake two-photon imaging during visual-experience manipulations

Awake imaging was performed in head-fixed mice using the CrownMotion platform (MaJn-Lab UG), comprising a tilted running disk with remotely controlled rotational resistance. Mice were habituated to head fixation and positioning on the disk before experimental imaging.

Disk resistance was maintained at an elevated level throughout the imaging session. This allowed the animals to run but reduced the probability of spontaneous locomotion. Approximately 30 s before acquisition of each image stack, the disk was fully blocked. Following habituation, mice remained stationary during image acquisition. Individual stacks required approximately 1–2 min. After each acquisition, the disk was released to the elevated-resistance running condition, allowing the animal to move between imaging periods. Blocking the disk during acquisition minimized movement artifacts in the high-resolution volumes, and releasing it between acquisitions avoided prolonged restraint, so that awake imaging could be repeated over extended sessions.

Repeated stacks were acquired from the same V1 volume using surface vasculature, stable structural landmarks, and the spatial arrangement of individual Cx36-EGFP plaques for relocation. Imaging volumes measured 200 × 200 × 40 µm (in two sessions, 250 × 250 × 50 µm) and were acquired using the same pixel size (0.16 µm), axial step size, pixel dwell time, laser-power strategy, and detector settings as the chronic anesthetized imaging.

Three visual-experience protocols were used. In the control condition, mice remained on their normal light–dark cycle, with dim ambient illumination between imaging bouts. In the light-to-visual-deprivation condition, mice were imaged at the first two time points under normal light conditions and were maintained in darkness from the third time point onward. In the condition with visual deprivation followed by 40 Hz stimulation, mice were visually deprived for 24 h before imaging and were imaged in darkness at the first two time points. From the third time point onward, animals were exposed to 40 Hz flickering white light using the stimulation paradigm described elsewhere (*60*). The enclosure surrounding the mouse and objective was illuminated with 40 Hz flickering light continuously between imaging time points, except during image-stack acquisition.

#### Targeted two-photon ablation and longitudinal imaging

PV^+^ interneurons were labeled in PV-Cre × Cx36-EGFP mice by intracortical injection of 200 nL AAV1-EF1α-double-floxed-hChR2(H134R)-mCherry-WPRE-HGHpA (1 × 10^12^ genome copies/mL; Addgene plasmid 20297), with Cre-dependent expression as described previously (*61*). The injection pipette was advanced to a depth of 0.5 mm below the pia and held in place for 2 min, then retracted to a depth of 0.3 mm. Virus was injected slowly at this depth, followed by a further 2-min waiting period before pipette withdrawal. Two to three injection sites were made in V1. Target cells were identified by mCherry fluorescence, and injection sites were confirmed post hoc to lie within V1 by confocal microscopy of fixed tissue.

Targeted two-photon phototoxic ablation was performed in mice aged 10–15 weeks using a protocol adapted from 2Phatal (*62*), with omission of the Hoechst 33342 photosensitizer. Spatially confined two-photon lesions have previously been used to target individual neuronal processes in layer 2/3 of mouse V1 (*63*). All ablations in the present study targeted PV^+^ interneurons in layer 2/3 of V1 at a depth of 150–200 µm.

Imaging was performed under isoflurane anesthesia to minimize locomotion-related image artifacts and reduce the need for repeated acquisitions and additional laser exposure. Animals remained anesthetized when successive image stacks were separated by no more than 1 h. For longer intervals, anesthesia was discontinued and mice were allowed to recover before being re-anesthetized and repositioned for the next acquisition.

Before ablation, one to three volumetric image stacks were acquired to ensure a stable baseline, one of which served as the pre-ablation reference for analysis. Stacks were acquired over a 200 × 200 µm field of view and a 60 µm axial range, using a 1.5 µm z-step, a pixel size of 0.16 to 0.21 µm, and a pixel dwell time of 0.72 µs. The target soma was then centered within the field of view, and the scan volume was reduced to 8 × 8 × 1 µm, with a pixel size of 0.4 µm and a pixel dwell time of 100 µs. The excitation wavelength was set to 800 nm, and the soma was scanned for 10 s at 16.7 Hz using approximately 75 mW at the objective–sample interface.

After phototoxic stimulation, volumetric stacks were acquired using the pre-ablation parameters to follow the targeted neuron and surrounding Cx36-EGFP plaques for approximately 24 h or longer. Two acquisition schedules were used to balance longitudinal coverage with temporal resolution; they could not be combined in one experiment because of fluorophore bleaching and photodamage to the surrounding tissue. In the slower time-course protocol, stacks were acquired every 2–4 h during the first 10–14 h and then at longer intervals up to 24–28 h (6 to 8 time points including the pre-ablation stack), with recovery from anesthesia between stacks; this measured overall plaque loss while avoiding continuous anesthesia and limiting laser exposure. In the short-interval protocol, stacks were acquired at intervals of about 5 min to 2 h during the first 3 to 8 h after ablation to resolve the early sequence of plaque dismantling, including splitting and fragmentation (Fig. 5F). To limit bleaching and photodamage, the next stack was acquired on the following day or, in two experiments, about 2 days after ablation, with further stacks in some experiments. Successful ablation was confirmed by progressive morphological changes in the targeted neuron, including dendritic beading and condensation of the soma, which appeared within about 1 h (at most 2 h) after stimulation. Experiments without these changes were stopped.

#### Longitudinal analysis of Cx36 plaque stability

Longitudinal Cx36 plaque stability was analyzed in 13 mice: 6 imaged in primary visual cortex (V1) and 7 in medial entorhinal cortex (MEC). A total of 1,363 Cx36-EGFP puncta were included, comprising 486 puncta in V1 and 877 in MEC, with 105 ± 34 puncta analyzed per mouse (mean ± SD; range, 57–150).

Before scoring, image brightness and contrast were adjusted between sessions to compensate for acquisition-level variation, including variation in laser power. Puncta were sampled throughout each field of view, with variation in plaque size and fluorescence intensity to cover the observable range. Puncta near the lateral or axial boundaries of the acquired volume were excluded because small positional shifts could move them outside the imaged stack.

Puncta were evaluated in two complementary tracking passes. In the forward pass, puncta were independently selected from the first imaging session and scored at all subsequent sessions at approximately 4-week intervals. In the backward pass, a second set was independently selected from the final imaging session and scored in reverse at approximately 4-week intervals. The two passes were temporally offset within each mouse by approximately 2 weeks, providing a combined scoring interval of approximately 2 weeks at the mouse level, although each individual punctum was normally scored in only one pass. This complementary selection captured both additional persistent plaques and plaques that appeared during the observation period and would therefore have been missed by selection from the first session alone. Overlap between the independently selected sets was identified retrospectively: 354 puncta were scored in both passes, and their backward-pass copies were excluded from the analytical dataset. Each retained punctum was followed across all sessions belonging to its assigned pass, preserving disappearance, reappearance, and other temporal fluctuations.

At each session, each punctum was assigned an ordinal score reflecting its appearance relative to the reference session for that pass: unchanged, 0; visibly brighter, +1; visibly weaker, −1; or absent or nearly absent, −2. The reference session was the first imaging session for the forward pass and the final imaging session for the backward pass. Puncta were included when they were evaluable in at least 3 sessions spanning more than 56 days; sessions more than 200 days after a punctum’s first session were not used, so that observation periods were comparable across mice and regions, and at most the first 6 sessions were analyzed.

Plaques were classified by fate: **lost** (reaching a score of −2 and remaining absent thereafter), **appeared** (initially absent at −2, subsequently becoming detectable and remaining so), or **persistent** (detectable at the first and last session). Within persistent puncta, those with no score change at any inter-session step were further classified as **stable**; all others were classified as **intensity-fluctuating**. Fate fractions and the stable/intensity-fluctuating split within persistent puncta were each compared between V1 and MEC by two-sided Wilcoxon rank-sum tests with Holm correction.

Manual scoring was used because a single automated procedure did not robustly accommodate acquisition and background variation across imaging periods of up to seven months. All scoring was performed by one rater. Intra-rater consistency was assessed on the duplicate pairs: in the 328 pairs in which both copies met the inclusion criteria, the two scorings agreed on stable versus non-stable in 74% (244 of 328). Agreement was higher in V1 (89%, 153 of 172 pairs) than in MEC (58%, 91 of 156 pairs), consistent with the greater proportion of non-stable puncta in MEC: a punctum near the stable/non-stable boundary may score differently when sampled across two windows offset by 2 weeks. Most disagreements concerned intensity change rather than presence: in 79 of the 84 discordant pairs (V1, 18 of 19; MEC, 61 of 65), both copies were scored as persistent. Agreement on loss and appearance cannot be assessed with these pairs, because a punctum selected in both passes was present in both the first and the final session.

For the example puncta in Fig. 2B, the ordinal scores were compared with a continuous measure. This was done for puncta in one imaging field with little whole-field brightness fluctuation across sessions; with the acquisition variability of the full dataset over months, such a measure could not be applied to all puncta. Each punctum was located by hand in every session, and its area was measured on images rescaled to a fixed fluorescence-intensity quantile (threshold at the 99.5th percentile of the green channel). Area was normalized to its value at first detection and plotted on a log2 scale. The area trajectories were consistent with the corresponding ordinal scores.

Potential effects of animal age and imaging duration were assessed in sensitivity analyses (fig. S2, A to D). Stability fractions were examined within sliding 90-day age windows, tested for association with imaging duration within each region, and recalculated after restricting trajectories to the first 112 or 56 days after each punctum’s first session. The 112-day analysis used the puncta of the primary dataset; the 56-day analysis dropped the requirement of a span of more than 56 days and included every punctum evaluable in at least 3 sessions.

#### FRAP recovery fitting and summary metrics

Images were filtered with a 2-pixel median filter before analysis. For each bleached plaque, an ROI was defined on the brightest z-plane of the plaque after brightness and contrast were equalized across sessions to standardize visualization. Fluorescence was quantified as the mean pixel intensity within the ROI. Background was estimated at each time point as the median intensity of two to five local background regions and subtracted from all channels. To correct for imaging variability between sessions, such as laser-power fluctuations, focus or alignment changes and gradual imaging-related photobleaching, the bleached plaque was normalized to unbleached reference puncta in the same field of view (4 to 9 nearby puncta per session). Each ROI, bleached or reference, was first expressed relative to its own pre-bleach value. At each time point, reference puncta outside the interval from Q1 − 1.5 × IQR to Q3 + 1.5 × IQR were excluded, and the bleached plaque intensity was divided by the median of the remaining reference puncta. The recovery trajectory was therefore scaled to 1 at the pre-bleach baseline.

Recovery was fitted with a single exponential starting at the lowest post-bleach value:

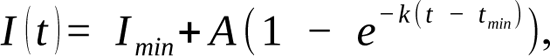

where t_min_ and I_min_ are the time and intensity of this minimum, k is the recovery rate constant and A is the recovery amplitude, so that I_min_ + A is the plateau. Recovery to the pre-bleach level was not assumed, because plaque intensity could change over months of imaging independently of FRAP. The plateau was therefore a free parameter, limited to the highest observed post-bleach intensity. When the fit reached this upper bound, the plateau was considered insufficiently constrained and was set to 1 (A = 1 − I_min_), and k was refitted. The plateau was 1 in 15 of 20 sessions and 0.70 to 1.16 in the other 5. A single exponential was used as a simple description of recovery, consistent with first-order replacement kinetics and standard FRAP analysis (*64*).

A preliminary fit was used to identify outlier time points as points whose absolute residual exceeded 3.5 times the unscaled median absolute deviation of the residuals, a robust outlier criterion based on the median absolute deviation (*65*). The model was then refitted on the retained points. The recovery half-time was computed as t_1/2_ = ln(2) / k. All 20 sessions had a post-bleach minimum below 0.40 and R² ≥ 0.50 for this fit (lowest R², 0.59).

Each session corresponds to one bleached punctum followed over time. Sessions were included only if they fulfilled all three criteria: sufficient photobleaching, clearly traceable recovery, and reliable estimation of the recovery half-time. Bleaching was considered insufficient when fluorescence intensity at the first post-bleach scan was ≥0.40 (18 sessions excluded). Recovery was not clearly traceable when intensity exceeded 0.70 at fewer than 10% of post-bleach time points or when the last post-bleach value was not above the first (7 sessions excluded). A reliable half-time estimate required that the post-bleach minimum was reached within 14 days and that the single-exponential model described the recovery, with R² ≥ 0.50 from the minimum onward and a mean signed residual (observed minus fitted intensity) of the last four time points of no more than 0.20 normalized intensity units (3 sessions excluded). Exclusion counts refer to the first criterion not fulfilled, in the order described above. Of 48 sessions, 20 were retained for analysis: 11 from MEC (8 mice) and 9 from V1 (6 mice).

Per-session summary metrics were derived from the raw recovery curves. These included the immediate post-bleach intensity, I_post_; the minimum post-bleach intensity, I_min_; the time of this minimum, t_min_; and the recovery half-time, t_1/2_. The drop amplitude, I_drop_, was I_post_ − I_min_. In 16 of 20 sessions, intensity fell further after the first post-bleach scan (I_drop_ 0.05 to 0.22 of the pre-bleach intensity; median, 0.12). In the other 4, the first post-bleach scan was the minimum. When I_post_ was estimated from all scans within the first 24 h, as described below for the k_mix_ analysis, 18 of 20 sessions showed a drop (I_drop_ > 0.002). The dependence of recovery half-time on bleach depth and region was assessed with a linear mixed-effects model:

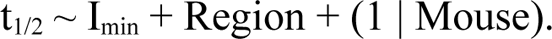

Mouse was included as a random intercept, and the model was fitted by maximum likelihood. Because I_min_ is the lowest of several post-bleach scans, measurement noise alone lowers I_min_ relative to I_post_. We therefore compared the observed decrease with a Monte Carlo null model in which recovery never decreases. For each of the 20 sessions, the underlying trajectory was the isotonic (non-decreasing) regression of the observed post-bleach trace at the session’s actual scan times. Noise was taken from the reference plaques of the same imaging field: each reference plaque was normalized as described above and divided by the robust median of the other reference plaques, and the log ratio of one randomly drawn reference plaque was applied multiplicatively to the trajectory. This preserved the magnitude and temporal correlation of the measured fluctuations, including those of the first post-bleach scan. I_post_ and I_min_ were then determined exactly as for the observed data. The simulated traces reproduced the scan-to-scan variability of the observed traces within the first 14 days; an additive noise model based on recovery-fit residuals exceeded this variability and was not used. The test statistic was the median decrease, I_post_ − I_min_, across the 20 sessions, and *P* was the fraction of 10,000 simulated datasets with a median decrease at least as large as observed. The observed median decrease (0.075) exceeded the null distribution (median, 0.029; 95th percentile, 0.050; *P* < 0.001).

#### Computational FRAP model and estimation of k_mix_

To test whether the timing of the non-monotonic FRAP recovery could be explained by spatially ordered turnover alone, we implemented a stochastic spatial model of a Cx36 plaque. The model simulates plaque geometry, non-uniform bleaching, optical weighting, background fluorescence, turnover, and intraplaque redistribution of bleached and unbleached connexons. I_post_, I_drop_, t_min_, and t_1/2_ were measured from the experimental FRAP traces, whereas k_mix_ was estimated from the spatial simulation. k_mix_ was therefore interpreted as an effective intraplaque exchange parameter under fixed model assumptions, not as a direct measurement of single-connexon diffusion. Model validation and sensitivity analyses are shown in fig. S3.

Each plaque was represented as an elliptical disk containing N = 100 connexons at fixed positions, drawn from a Gaussian density within the ellipse and ranked by normalized distance from the center and grouped into 20 concentric rings of five. The ellipse had semi-axes of 0.50 and 0.72 µm, giving an aspect ratio of 1.44, chosen to approximate the median aspect ratio of detected Cx36 plaques in MEC and V1 (median, 1.36; IQR, 1.21–1.61; n = 35,153 plaques). This was consistent with the non-circular, elongated gap-junction plaque morphology visible in freeze-fracture EM images of Cx36-containing junctions (*34*). The concentric-ring arrangement was used as a modeling simplification to implement spatially ordered turnover.

The bleach pattern was modeled as a stochastic outside-in gradient. Connexons were ranked by ring index plus Gaussian noise (σ = 3 rings), and the highest-ranked fraction was assigned as bleached, preferentially affecting peripheral connexons. For each session, the bleached fraction was adjusted so that the simulated trace started at the observed post-bleach intensity, I_post_. This initial calibration was performed with k_mix_ = 0 and no turnover, so that the bleached fraction only set the immediate bleach depth before recovery dynamics were simulated. Each objective-function evaluation averaged 16 stochastic simulation replicates to reduce Monte Carlo variance. Simulation inversion was used because I_post_ depends not only on how many connexons were bleached, but also on their spatial distribution within the plaque, point-spread-function weighting, and the background fluorescence offset.

I_post_ was estimated from observations acquired within 24 h after bleaching. If any observation within this window exceeded the first post-bleach scan, the first scan was treated as an underestimate of the true post-bleach intensity, likely reflecting noisy quantification of the immediate post-bleach state, for example from focus or alignment differences in the first post-bleach acquisition. Because the FRAP recovery measurements in Fig. 2 showed recovery half-times of days to weeks, increases within the first 24 h were attributed to measurement variability rather than Cx36 turnover. In these sessions, I_post_ was defined as the mean of all observations within the 24 h window, and fitting used only observations beyond 24 h. Otherwise, the first post-bleach observation was used as I_post_, and fitting used all subsequent observations.

Turnover was implemented as peripheral addition and central removal, following the gap-junction replacement scheme proposed previously (*36*). The number of connexons replaced per simulation step, n_turn_, was determined from the session-specific turnover rate estimated from the exponential FRAP recovery half-time, t_1/2_. At each step, n_turn_ connexons were removed from the plaque with a bias toward the center: connexons in inner rings had the highest probability of removal, and connexons in outer rings had the lowest probability. The same number of connexons was then added to bleached positions with the opposite spatial bias: peripheral dark positions were most likely to be filled, and central dark positions were least likely to be filled. The number of connexons replaced per step was rounded down to an integer (0 to 19 across sessions). One simulation step corresponded to about 1 day.

Intraplaque exchange was implemented by randomly swapping connexon positions. At each simulation step, n_swap_ = k_mix_ × N / 2 randomly selected connexon pairs exchanged positions, redistributing bleached and unbleached labels without changing the total number of connexons. The number of swapped pairs was rounded down to an integer, so the exchange rate was resolved in steps of 0.02.

The simulated fluorescence was the sum of fluorescent connexons weighted by a Gaussian point-spread function centered on the plaque, combined with a fixed background floor. The point-spread-function width, σ_PSF_, and background floor, bg_frac_, were treated as global nuisance parameters rather than fitted separately for each plaque, because fitting them per session would add poorly constrained degrees of freedom and could absorb the recovery dynamics used to estimate k_mix_. We first defined a plausible parameter range, spanning σ_PSF_ = 0.06–0.12 µm and bg_frac_ = 0.10–0.35. For the per-session estimates shown in the main analysis, we used non-boundary default values within this range, σ_PSF_ = 0.09 µm and bg_frac_ = 0.25, and held them constant across sessions.

To assess whether conclusions depended on this default choice, the full analysis was repeated across the complete 7 × 6 parameter grid. Across all 42 parameter combinations, the MEC > V1 direction of the regional k_mix_ effect was preserved. Six of 42 combinations reached P < 0.05 and 15 of 42 reached P < 0.10 (fig. S3D). Variance decomposition using a linear mixed-effects model showed that session identity explained 74.9% of the variance in k_mix_, whereas σ_PSF_ explained 1.1% and bg_frac_ explained <0.1%. Thus, nuisance-parameter choice had limited influence relative to session-level variation.

k_mix_ was estimated from the recovery phase only. The recovery onset, t_min_, was identified as the time of the fluorescence drop minimum in a LOESS-smoothed trajectory (span = 0.35), and k_mix_ was estimated by minimizing the mean-squared error between simulated and observed intensity for observations after t_min_. Each objective-function evaluation averaged 12 stochastic simulation replicates to reduce Monte Carlo variance, and Brent-bounded optimization was run once per session over k_mix_ values from 0.001 to 1.0. Sessions with no detectable intensity drop, defined as a drop amplitude ≤0.002 normalized intensity units (2 sessions), were assigned k_mix_ = NA and excluded from k_mix_ analysis. Sessions in which the no-mixing model fit strictly better than the optimized k_mix_ model, corresponding to an MSE ratio <1.0, were assigned k_mix_ = 0.

Regional differences in t_min_ were tested with a linear mixed-effects model with post-bleach intensity, region, and recovery half-time as fixed effects and mouse as random intercept: t_min_ ∼ I_post_ + Region + t_1/2_ + (1 | Mouse).

I_post_ and t_1/2_ were included as mean-centered covariates, because post-bleach intensity affects when the drop occurs and the turnover rate sets the recovery timescale. For this statistical model, I_post_ was the first post-bleach measurement, not the 24-h value used for the simulation. For the coefficients in Fig. 3B, continuous predictors were standardized and the drop duration was counted from the first post-bleach scan. The model was fitted by maximum likelihood. Regional differences in k_mix_ were tested with k_mix_ ∼ Region + (1 | Mouse), also fitted by maximum likelihood. I_post_ and t_1/2_ were not included as covariates, because both already enter the k_mix_ estimate: I_post_ sets the simulated bleach fraction and t_1/2_ sets the turnover rate. Because k_mix_ depends on the stochastic simulation, the seed set used for the primary analysis was fixed before the regional difference was examined, and the estimation was then repeated with 20 independent sets of simulation seeds (12 runs per simulated curve) to assess robustness. k_mix_ was higher in MEC than in V1 in all 20 repetitions (LMM P = 0.017 to 0.35; median, 0.09).

#### Quantification of plaque structure during visual-experience manipulations

The awake imaging dataset comprised 24 sessions from 9 mice (control, 8 sessions; visual deprivation followed by 40 Hz stimulation, 9; normal light followed by visual deprivation, 7). Each session contained 8 to 10 z-stacks acquired over about 4 h (41 to 51 planes at 1-µm steps, except the last two stacks of one session with 33 and 19 planes; 0.16 µm per pixel), with Cx36-EGFP in the green channel and lipofuscin autofluorescence in the red channel.

Movement during scanning can shift the lower part of a plane relative to the upper part. Each plane was divided into 128-row blocks, and each block was aligned to the corresponding block in the neighboring planes by phase correlation. A plane was classified as torn when the block shifts showed a single step larger than 8 pixels. Drift between planes was corrected by adding plane-to-plane shifts outward from the middle plane. Torn planes, planes with a shift larger than 30 pixels and planes more than 150 pixels from the stack median were excluded, leaving 97.4% of planes for analysis.

Planes were smoothed with a Gaussian filter (σ = 2 pixels). Cx36-EGFP puncta were detected above the 99.7th percentile of green intensity in the first two time points (chosen among the 99.5th to 99.9th percentiles because it gave the most similar puncta counts across sessions), and this threshold was kept for all later time points, because acquisition settings were unchanged within a session. A green object at least 75% covered by red signal was classified as lipofuscin. Objects were linked across planes into three-dimensional puncta, allowing gaps of up to two planes, and touching puncta were separated by a watershed. Area and intensity were measured on the brightest plane of each punctum, at half of its maximum intensity above background, to minimize the dependence of the measured area on overall brightness.

Each time point was registered to the first on the red channel, so that the Cx36-EGFP signal did not influence the alignment. Lipofuscin granules served as landmarks for the lateral and axial shifts, and remaining local distortions were corrected by the median shift of neighboring puncta within 300 pixels. Puncta were followed from each time point to the next. For each candidate, a likelihood ratio compared the hypothesis that it was the same punctum with the hypothesis that it was an unrelated punctum nearby, based on lateral distance, depth and the ratios of area and intensity. The acceptance threshold was set on synthetic follow-up stacks, made from real baseline stacks shifted by the session’s own measured motion, dimmed by its measured bleaching and given new noise, so that the identity of every punctum was known. The threshold minimized the sum of incorrect and missed assignments. A punctum was scored as lost only when its best candidate provided evidence against punctum identity; otherwise, that time point was not evaluated, so that a failed detection was not counted as loss.

Whole-field brightness varied between time points in both channels together. The deviation of the lipofuscin signal from its smooth trend within each session was therefore divided out of the green channel, while the trend itself was kept. Single measurement steps larger than 2 SD of the steps in the first interval (about 11 min, when no biological change is expected) were treated as measurement errors and excluded from the slope fits, without excluding the punctum. Area and intensity change were calculated for each punctum as the least-squares slope divided by the fitted starting value, and the session value was the median over puncta. Net change was the percentage of puncta lost in the forward analysis minus the percentage gained when the same analysis was run backward from the last time points; subtraction cancels technical losses that occur symmetrically in the two tracking directions. Lipofuscin granules were analyzed with the same pipeline as a reference for objects that do not change. The measurement floor (gray band in fig. S4, D to F) indicates the change expected from measurement noise alone. For area and intensity, it was the 95th percentile of the absolute session-level slopes obtained after shuffling the time points within each punctum (200 shuffles per session), or of the absolute area or intensity slopes of lipofuscin granules. For net change, it was the 95th percentile of the lipofuscin net change. The shuffle and net-change estimates were computed over all sessions and over sessions with at least 100 puncta or granules, and for each outcome the smallest estimate was used.

Values were averaged per animal and condition and are shown as mean with 90% confidence interval. Conditions were compared by repeated-measures ANOVA on the 7 mice imaged in all three conditions, with the Friedman test as a non-parametric check.

#### Quantification of Cx36-EGFP plaque dynamics after cell ablation

Cx36-EGFP punctum intensity was quantified from longitudinal two-photon image stacks acquired before and after targeted cell ablation. The red channel reported the morphology of mCherry-labeled PV^+^ interneurons, whereas the green channel reported Cx36-EGFP puncta.

To correct for variation in green-channel fluorescence between time points, each post-ablation image stack was intensity-normalized to the corresponding pre-ablation reference stack by quantile mapping of the global pixel-intensity distribution. Green-channel pixel values from the complete three-dimensional stack were mapped to the corresponding pre-ablation distribution using piecewise-linear interpolation across 53 control points spanning the 0th to 99.9th percentiles, with denser sampling above the 50th percentile. This procedure corrected global fluorescence differences between time points without altering pixel locations or image geometry. Quantile mapping was used only for this dataset. After ablation, the targeted neuron showed dendritic beading, which may have changed brightness, optical density and light scattering in the field, so that imaging settings and measured intensities differed between time points. Brightness could therefore not be referenced to unchanged structures as in the other datasets (reference puncta for FRAP, lipofuscin for fig. S4).

Regions of interest (ROIs) were drawn manually in ImageJ around individual Cx36-EGFP puncta. ROIs were two-dimensional polygons assigned to the z-plane containing the brightest punctum signal, as determined from the z-intensity profile. No automated image registration was applied, because the tissue around the ablated neuron deformed non-rigidly after ablation. Instead, puncta were relocated visually at each time point using persistent local anatomical landmarks in the red and green channels, and the corresponding ROI was positioned manually.

For each ROI at each time point, punctum intensity was measured as the mean of all pixels within the ROI polygon on a maximum-intensity projection over the annotated z-plane and its two immediate neighbors (a fixed ±1-plane window). Because the stacks were not registered, small axial shifts between time points could move a punctum to a neighboring plane; the fixed three-plane window captured the punctum at every time point with the same rule.

Global image background was estimated from multiple background ROIs placed in different z-planes of the same image stack. Background values were pooled within each time point and subtracted from all punctum measurements. Each punctum was subsequently normalized to its own pre-ablation value, such that normalized intensity equaled 1 at t=0.

Plaque loss was analyzed in all eight ablation experiments (five mice), and intensity trajectories in the three experiments imaged with the slower time-course protocol. For the plaque-loss analysis, approximately 10 Cx36-EGFP puncta per experiment were selected that could be assigned unambiguously to dendrites of the targeted neuron, together with approximately 10 puncta assigned unambiguously to dendrites not belonging to the targeted neuron in the same field. Assignment was performed using only the pre-ablation image stacks, by two observers blinded to all post-ablation images and outcomes; only puncta assigned to the same class by both were used. Puncta were classified as associated with the targeted neuron when the supporting dendrite could be traced continuously to the mCherry-labeled soma; puncta on dendrites arising from other somata or not continuous with the targeted cell were classified as controls. Each punctum was then scored as retained or lost at the first stack acquired about 1 to 2 days after ablation (21 to 28 h in six of the eight experiments, 45 and 52 h in two); a punctum was classified as lost when it could no longer be identified at its pre-ablation location using the same display and assessment criteria applied across time points. This endpoint used all five mice (eight ablation experiments) and was tested with a binomial generalized linear mixed model on puncta counts (lost vs retained; dendrite class as fixed effect, animal and experiment as random effects) and a likelihood-ratio test (Fig. 5E).

Intensity trajectories were quantified in the three mice imaged with the slower time-course protocol, whose evenly spaced stacks allowed the time course of loss to be measured. Fig. 5G shows the per-punctum time course for one animal (left, 9 puncta on three dendrites) and, across all three animals, all 25 tracked puncta across nine dendritic groups (right), imaged at 6 to 8 time points over approximately 24 to 28 h. In the right panel, the 16 puncta that fell below detection are placed at their time to half-signal, and the 9 that remained detectable are shown after an axis break. The time to half-signal was the interpolated time at which a normalized trace crossed 0.5, computed only for puncta that fell below detection, whose intensity was set to 0 at the first time point at which they were no longer detected; the median was 8.3 h. Coordination of loss along dendrites was tested by permuting dendrite labels within each animal (20,000 permutations, one-sided) and comparing within- versus between-dendrite trajectory distances (P = 0.51). Distance from the soma and punctum size were z-scored within animal, and their relation to loss timing was tested by Spearman correlation over the 16 puncta that fell below detection (distance, ρ_s_ = −0.01, P = 0.98; size, ρ_s_ = −0.15, P = 0.58). In Fig. 5G, puncta that remained detectable were further divided by their last normalized intensity into reduced (below 0.66) and stable (0.66 or above). The cut-off corresponds to a loss of about one-third of the pre-ablation signal; it was chosen so that a plaque that split or lost part of its connexons, as seen in Fig. 5F, would fall below it, with a tolerance for measurement fluctuations. The six stable puncta stayed at or above 0.66 at every time point, whereas the three reduced puncta fell below it at 2 to 5 time points. This division was descriptive and was not used in any statistical test.

#### Visual deprivation and light re-exposure

For electrophysiology and visual-experience experiments, mice were assigned to control, visual-deprivation, or recovery conditions. Control animals were maintained under a normal 12 h light / 12 h dark cycle. For visual deprivation, mice were transferred in their home cage to a custom-built dark chamber located in a separate unlit room for 2, 4, or 24 h, depending on the experiment. For recovery experiments, mice were visually deprived for 24 h and then returned to normal light conditions for the indicated recovery period.

#### Paired electrophysiology and interneuron classification

Electrical coupling was measured by paired whole-cell patch-clamp recordings of neighboring interneurons in acute slices. GAD-EGFP and PV-EGFP mice were deeply anesthetized with isoflurane and transcardially perfused with ∼20 mL of ice-cold sucrose solution containing, in mM: 212 sucrose, 26 NaHCO₃, 1.25 NaH₂PO₄, 3 KCl, 7 MgCl₂, 10 glucose, and 0.2 CaCl₂. The solution was continuously aerated with carbogen gas (95% O₂/5% CO₂, pH 7.4). During the entire procedure, light exposure to the animals’ eyes was minimized. Acute coronal sections containing V1, S1 or M1 were cut at 300 µm using a vibratome (Slicer HR2, Sigmann Elektronik) and incubated at ∼30–32°C in carbogenated extracellular solution containing, in mM: 125 NaCl, 25 NaHCO₃, 1.25 NaH₂PO₄, 2.5 KCl, 2 CaCl₂, 1 MgCl₂, and 25 glucose.

Individual slices were transferred into a submerged chamber mounted on an upright microscope (BW-X51, Olympus) and superfused with carbogenated extracellular solution maintained at ∼32°C at a perfusion rate of ∼3.0 mL/min. Cells in upper layer II/III within V1, S1 or M1 were viewed with DIC optics, and EGFP expression was visualized. Recordings were performed using a HEKA PatchMaster EPC 10 amplifier. Recording pipettes were pulled from borosilicate capillaries with a tip resistance of ∼4–6 MΩ and filled with a low-Cl⁻ potassium-based solution containing, in mM: 130 K-gluconate, 10 Na-gluconate, 10 HEPES, 10 phosphocreatine, 4 NaCl, 4 Mg-ATP, and 0.3 GTP, with pH adjusted to 7.2 with KOH. Signals were filtered at 3 kHz, and liquid junction potentials were not corrected.

Dual patch-clamp recordings were performed on adjacent cells with somatic distances <200 µm (mean distance, 47 µm). Recorded cells were further classified into fast-spiking (FS) and late-spiking (LS) cells based on electrophysiological properties, as described previously (*66*, *67*). In brief, FS cells had a maximum firing rate higher than 80 Hz, and LS cells were non-FS cells with a first-spike latency longer than 200 ms. All PV-EGFP-positive cells were classified as FS cells for analysis; 178 of 186 PV-EGFP-positive cells fulfilled the electrophysiological FS criterion, whereas 8 of 186 did not.

To test for electrical coupling, cells were first held at −70 mV under current-clamp configuration. A 500-ms step current pulse (−400 pA) was applied to the first cell, and voltage responses were measured in both cells. This protocol was repeated 50 times and then applied to the second cell. Series resistance was not compensated during recording. Voltage artifacts introduced by current injections were removed and manually examined. All voltage traces shown in the results and used for data analysis were corrected before analysis. Junctional conductance was calculated based on basic two-cell model-derived formulae (*68*).

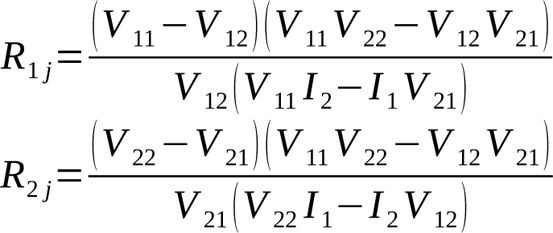

where R₁ⱼ and R₂ⱼ are the respective junctional resistances of cell 1 and cell 2. I₁ is the current injected into cell 1; V₁₁ is the voltage response in cell 1 to current injection into cell 1; V₁₂ is the voltage response in cell 2 to current injection into cell 1. I₂ is the current injected into cell 2; V₂₂ is the voltage response in cell 2 to current injection into cell 2; and V₂₁ is the voltage response in cell 1 to current injection into cell 2. Mean junctional conductance was calculated as the inverse of the mean of R₁ⱼ and R₂ⱼ and used to report coupling strength. Coupling probability was also determined for each pair.

The principal analysis examined V1 FS-FS pairs across the visual-deprivation time course, including control, 2 h, 4 h, and 24 h visual deprivation, and recovery after light re-exposure. For anatomical specificity, FS-FS pairs were additionally recorded in primary somatosensory cortex (S1) and primary motor cortex (M1) using the same paired patch-clamp approach.

#### Statistics and software

Statistical tests are specified for each analysis above. Trend tests across ordered conditions used the Cochran–Armitage test for proportions and the Jonckheere–Terpstra test for continuous variables. Pairwise comparisons used Fisher’s exact test or Wilcoxon rank-sum tests, as appropriate. Pairwise regional comparisons following linear mixed-effects models (Fig. 1, B and C, and fig. S1C) were Tukey-adjusted. The 14 tests shown in Fig. 4, D to F, were Holm-corrected as one family. To test whether 24 h of deprivation changed coupling probability differently between pair types or between regions, coupling of each pair (yes or no) was modeled by logistic regression with deprivation, group, and their interaction, with V1 FS-FS pairs as one of the groups; the interaction was assessed with a likelihood-ratio test. Correlations were assessed using Pearson’s or Spearman’s correlation, as appropriate. When repeated measures within animals were present, linear or generalized linear mixed-effects models were fitted with animal as a random intercept. Electrophysiological comparisons were made at the level of recorded pairs. Significance thresholds were *P < 0.05, **P < 0.01, and ***P < 0.001.

Statistical analysis and figure generation were performed in R 4.5 and Python 3.10 using custom scripts. Linear mixed-effects models were fitted in R using lme4, lmerTest, and nlme. Confocal and two-photon image stacks were preprocessed in Fiji/ImageJ and analyzed with custom Python and R pipelines. Electron-microscopy plaque diameters were measured in Reconstruct (*56*). Cell morphology in phototoxic-ablation experiments was reconstructed by semi-automated tracing in Imaris 8.0.2 (Bitplane). Confocal acquisition used ZEN 2010 software (Carl Zeiss), and electrophysiology acquisition used HEKA PatchMaster with an EPC 10 amplifier. Generative AI (Claude, Anthropic, Claude Opus 5.5) was used to assist with the development, refinement, and debugging of analysis code. All AI-assisted code was reviewed and validated by the authors.

---

**Fig. S1.**
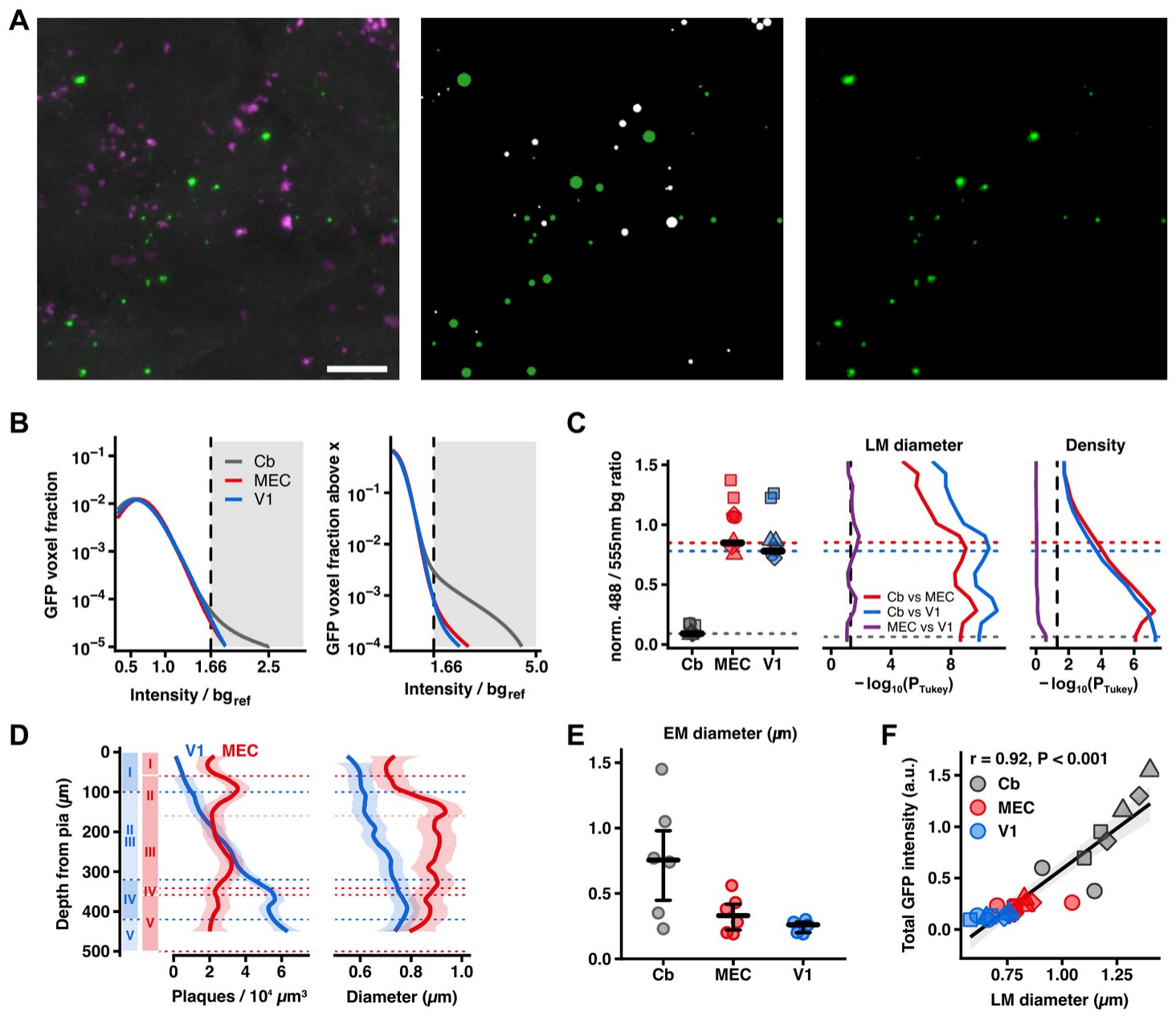
Automated Cx36-EGFP plaque detection validates regional differences and reveals within-region organization. (**A**) Representative confocal field from MEC. Left: raw two-channel image. Green, Cx36-EGFP; magenta, autofluorescence reference in the red channel after 555-nm excitation. Middle: classified image. White, lipofuscin; green, Cx36-EGFP signal. Right: maximum-intensity projection of the green channel, restricted to the Cx36-EGFP objects detected on that projection (2D illustration). Scale bar, 10 µm. (**B**) Threshold selection for Cx36-EGFP punctum detection. Left: per-region GFP voxel-intensity histograms normalized to the dataset-wide background reference (bg_ref_); shaded area indicates voxels above threshold. Right: complementary cumulative distribution function (CCDF). All three regions deviate from log-linear background decay at a similar intensity threshold (1.66 × bg _ref_, dashed line), supporting use of a common detection threshold. Cb, cerebellum; MEC, medial entorhinal cortex; V1, primary visual cortex. (**C**) Robustness of regional differences to the lipofuscin exclusion threshold, alpha. Left: per-image alpha values (n = 8 hemispheres per region from 4 mice; matching symbols indicate the same animal across regions). Dotted lines indicate the adopted per-region threshold, defined as the 25th percentile. Middle and right: Tukey-corrected P values from linear mixed-effects models with mouse as random intercept for light-microscopy (LM) plaque diameter and density as alpha varies from 0.05 to 1.5. Dashed line, P = 0.05. (**D**) Plaque density (plaques per 10⁴ µm³) and diameter as a function of depth from the pia in V1 and MEC, measured in the first 10 µm of each stack. Bins of 20 µm with at least 30% of the image’s largest bin area are included and shown where at least 6 of 8 hemispheres contribute (to 460 µm). Lines, LOESS smooth ± 95% confidence interval; layer bars and dotted lines, approximate layer borders from the literature and the Allen Mouse Brain Atlas (in MEC, layer IV, the lamina dissecans, lies at the III/V border). n = 8 hemispheres from 4 mice per region. ( **E**) EM plaque diameter, one dot per plaque (17 plaques: Cb 6, MEC 6, V1 5; 2 mice, sections pooled). Bars, median ± interquartile range. No statistical test. (**F**) Mean confocal plaque diameter vs mean total punctum intensity per hemisphere and region (n = 24 hemisphere-by-region measurements from 8 hemispheres of 4 mice, pooled across regions). Total intensity, mean intensity × volume of each punctum, averaged per hemisphere and region. Line, linear fit ± 95% confidence interval. Pearson r = 0.92, P < 0.001

**Fig. S2.**
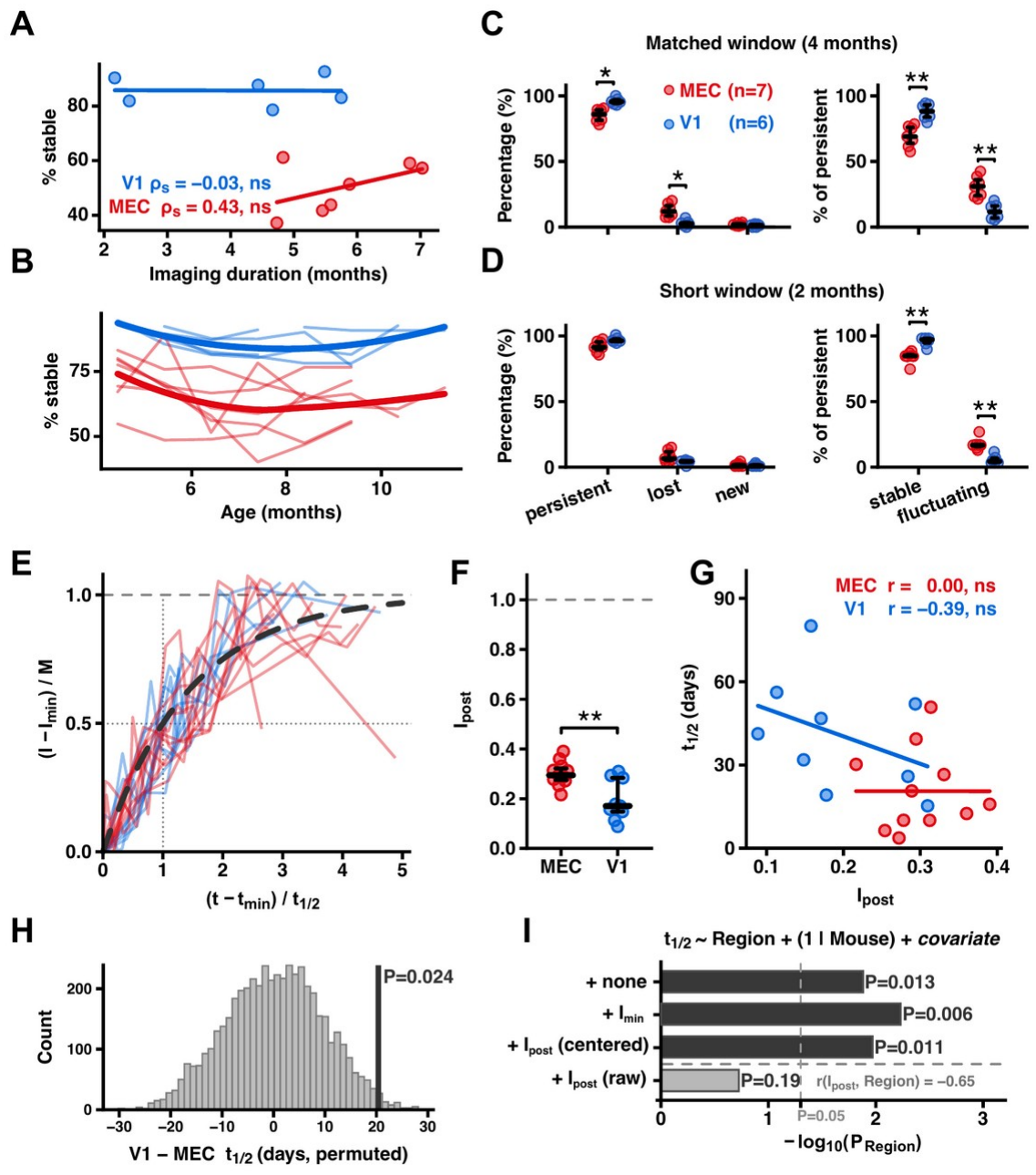
Regional differences in plaque stability and FRAP recovery are robust to potential confounders. (**A**) Percentage of stable junctions as a function of total imaging duration per mouse. Lines, linear fit per region; Spearman correlation, backward-pass duplicate puncta removed. Imaging duration did not predict stability (V1, ρ _s_ = −0.03, ns; MEC, ρ_s_ = 0.43, ns). (**B**) Percentage of stable junctions across sliding 3-month bins as a function of animal age at bin center in MEC and V1. % stable, puncta without intensity change within each 90-day bin; backward-pass duplicate puncta removed. Lines connect successive bins from the same mouse; thick lines, LOESS smooth per region. MEC, n = 7 mice; V1, n = 6 mice. (**C**) Percentage of puncta classified as persistent, lost or new (all puncta, left) and as stable or fluctuating (among persistent puncta, right) over a matched 4-month window (112 d) in MEC and V1. Points, individual mice (MEC, n = 7; V1, n = 6). Bars, median ± interquartile range. Wilcoxon rank-sum test, Holm-corrected within each plot. *P < 0.05, **P < 0.01. (**D**) Same classification as in C using a short 2-month window (56 d). Statistics as in C. **P < 0.01. (**E**) FRAP recovery curves from all 20 sessions collapsed onto a normalized time axis, τ = (t − t_min_)/t_1/2_, with normalized fluorescence plotted as (I − I_min_)/M, where M is the fitted recovery amplitude (A in Methods). Dashed curve, theoretical single-exponential recovery model, y = 1 − 2^−τ^. Dotted lines mark τ = 1 and y = 0.5. (**F**) Distribution of immediate post-bleach fluorescence intensity, I_post_, normalized to pre-bleach baseline, in MEC and V1. Bars, median ± interquartile range. Wilcoxon rank-sum test. **P < 0.01. (**G**) Within-region correlation between I_post_ and recovery half-time, t_1/2_. Pearson correlation: MEC, r = 0.00, ns; V1, r = −0.39, ns. (**H**) Permutation test for the regional difference in t_1/2_. Region labels were shuffled 5,000 times among mice. Histogram, null distribution of mean V1 − MEC differences; solid line, observed difference. Two-sided P = 0.024. (**I**) Linear mixed-effects model robustness analysis. For each model, −log_10_(P) for the region coefficient is shown for t_1/2_ ∼ region + covariate + (1| mouse). Covariates included raw I_post_, I_min_, and within-region-centered I_post_. Mouse random-effect variance was estimated as zero across all models. Raw post-bleach intensity correlates with region (r = −0.65), complicating the separation of their respective effects.

**Fig. S3.**
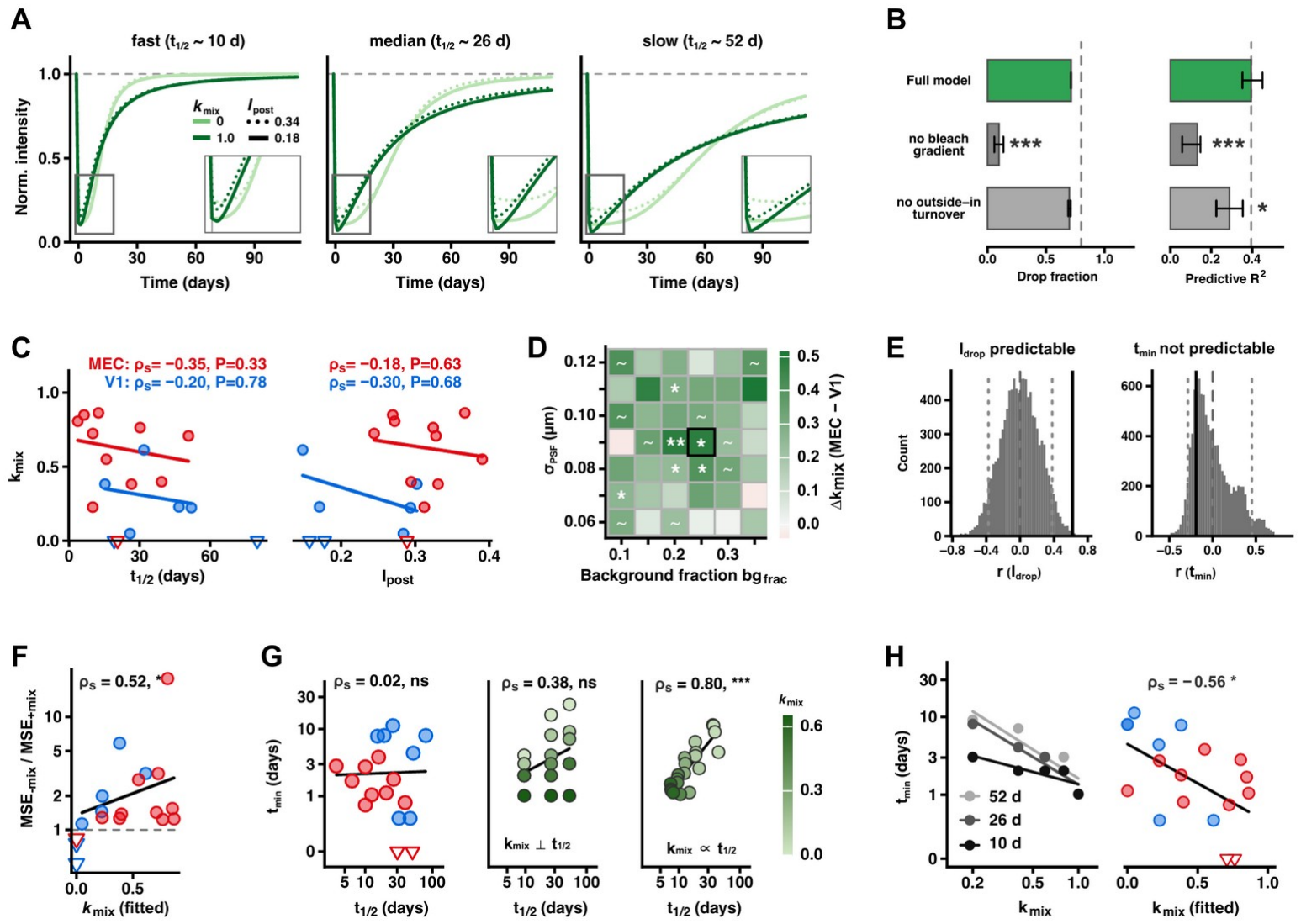
Validation of the bleaching model and k_mix_ estimation. (**A**) Simulated recovery curves for three turnover speeds: fast, t_1/2_ ≈ 10 d; median, t_1/2_ ≈ 26 d; and slow, t_1/2_ ≈ 52 d. Curves are shown for different values of k_mix_ (0, 1) and I_post_ (0.18, 0.34). Insets show the early recovery phase. (**B**) Analysis of individual model components by selective omission. Left: drop fraction, the proportion of simulated plaques (672 per model: 7 bleach depths × 8 turnover rates × 12 seeds) in which the model predicts an intensity dip. Right: R² of the product-law prediction of drop amplitude, I_drop_ ∼ I_post_ × (1 / t_1/2_). Without the bleach gradient, the model predicted a dip in only about 10% of simulated plaques and failed to recover the drop amplitude. Without outside-in turnover, the drop fraction was preserved but amplitude accuracy was reduced. Error bars, 95% confidence interval over the 12 simulation seeds; dashed lines, experimental data (left) and full model (right). Two-proportion z-test (drop fraction) and Fisher z-test (R²) against the full model. *P < 0.05; ***P < 0.001. (**C**) Relationship between k_mix_ and turnover half-time, t_1/2_, or post-bleach intensity, I_post_, within each region. Colored lines, linear fit per region (Spearman correlation); open triangles indicate sessions in which k_mix_ was set to 0 by the MSE-based criterion (excluded from correlations). No correlation was significant (MEC: t_1/2_, ρ_s_ = −0.35, P = 0.33; I_post_, ρ_s_ = −0.18, P = 0.63. V1: t_1/2_, ρ_s_ = −0.20, P = 0.78; I_post_, ρ_s_ = −0.30, P = 0.68). (**D**) Robustness of the MEC − V1 difference in k_mix_ across 42 combinations of point-spread-function width (σ_PSF_) and background (bg_frac_) parameters. Color indicates the median MEC − V1 difference in k_mix_; values indicate per-tile P values from linear mixed-effects models (∼P < 0.10; *P < 0.05; **P < 0.01). Black border, default parameters: σ_PSF_ = 0.09 µm, bg_frac_ = 0.25. The mixed-effects estimate of the regional difference was positive (higher in MEC) in all 42 parameter combinations; 6 reached P < 0.05. (**E**) One-sided cross-prediction test. Gray bars, null distribution of r from 10,000 sets of 20 grid cells drawn at random (without replacement) from the simulation grid; dotted lines, 5th and 95th percentiles; solid line, observed r; dashed line, r = 0. Model session parameters predicted I_drop_ out of sample (left; r = 0.62, P = 0.002) but did not predict t_min_ (right; r = −0.19, P = 0.80). (**F**) Relationship between fitted k_mix_ and model fit improvement, quantified as MSE_−mix_ / MSE_+mix_. Spearman correlation: ρ_s_ = 0.52, P = 0.026, n = 18. Open triangles indicate sessions in which k_mix_ was set to 0 by the MSE-based criterion. (**G**) Relationship between turnover half-time, t_1/2_, and drop duration, t_min_. Left: experimental data, ρ_s_ = +0.02, ns; sessions with t_min_ ≈ 0 are shown as triangles and excluded from the correlation. Middle: simulation with k_mix_ independent of turnover, ρ_s_ = +0.38, ns. Right: simulation with k_mix_ covarying with turnover, ρ_s_ = +0.80, ***P < 0.001. (**H**) Relationship between k_mix_ and t_min_. Left: model simulation across three turnover speeds (slow, 52 d; median, 26 d; fast, 10 d); the negative k_mix_ – t_min_ relationship held at all three turnover speeds. Right: empirical data; ρ_s_ = −0.56, *P = 0.016. Triangles, sessions with t_min_ ≈ 0; these are shown at the baseline and included in the correlation (n = 18). Excluding them gives ρ_s_ = −0.52, P = 0.039.

**Fig. S4.**
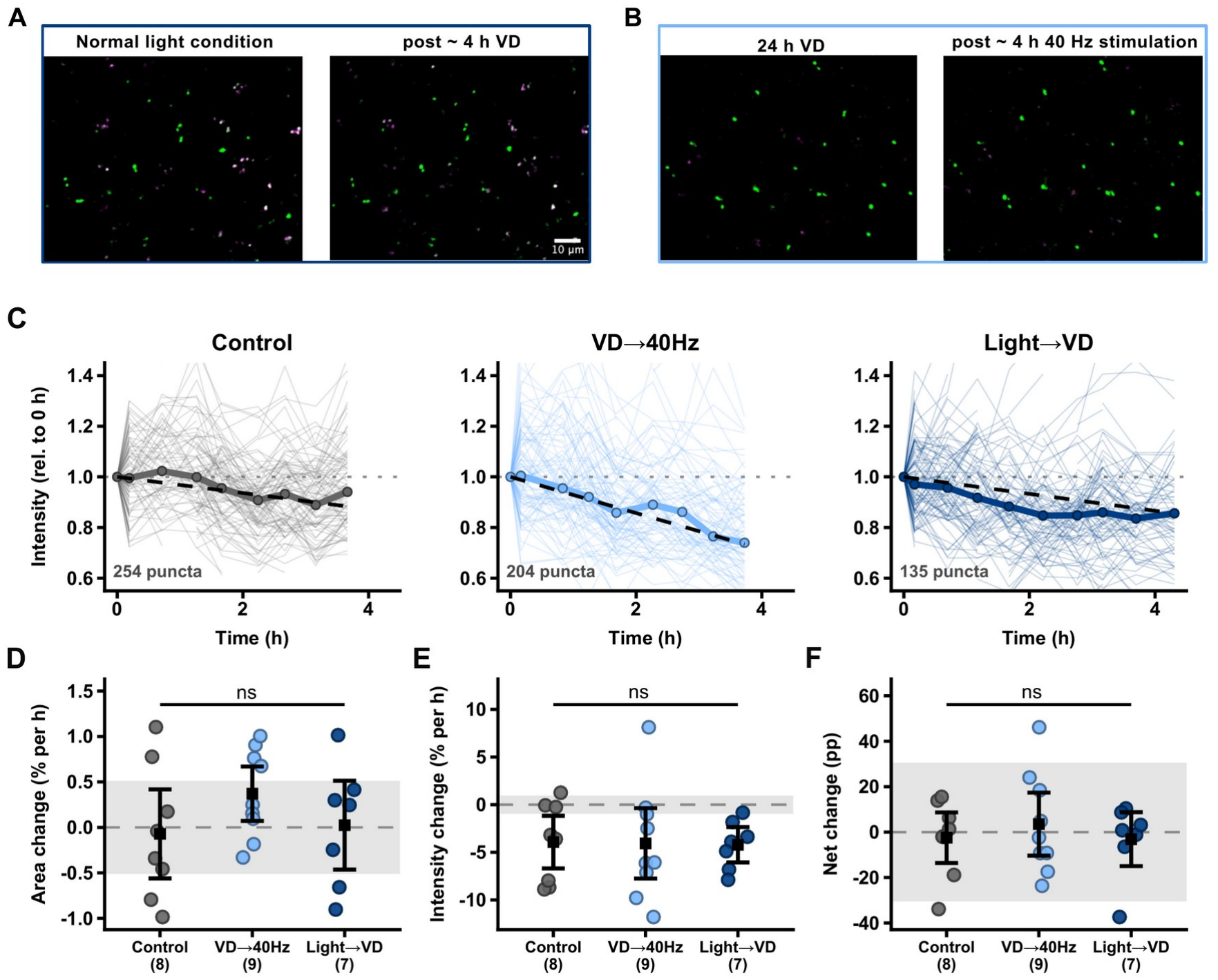
Cx36-EGFP plaque structure shows no condition-dependent change during visual deprivation or 40 Hz flickering light stimulation in awake mice. (**A, B**) Matched fields from one session per manipulation, at the start of imaging and after about 4 h. Green, Cx36-EGFP; magenta, lipofuscin autofluorescence. (**A**) Normal light followed by visual deprivation. (**B**) 24 h visual deprivation followed by 40 Hz stimulation. Scale bar, 10 µm. (**C**) Cx36-EGFP intensity over the session in one example session per condition, each punctum normalized to its own first time point. Thin lines, 120 randomly selected tracked puncta per session; thick line with points, median trace; dashed line, median per-punctum slope; both computed from all tracked puncta. All tracked puncta: control, 254 puncta, −3.2% per h; VD→40 Hz, 204 puncta, −7.1% per h; Light→VD, 135 puncta, −3.4% per h. (**D to F**) Change in punctum area (D) and intensity (E) per hour, and net change (F; forward loss minus backward gain, percentage points). One point per animal; mean ± 90% confidence interval; gray band, measurement floor (smallest of the estimates from time-point shuffling and from lipofuscin; see Methods). n = 24 sessions from 9 mice (Control 8, VD→40 Hz 9, Light→VD 7 sessions); sessions lasted about 4 h (3.7 to 4.4 h). Repeated-measures ANOVA on the 7 animals imaged in all three conditions: area P = 0.42, intensity P = 0.96, net change P = 0.67; Friedman tests gave the same result. ns, not significant.

